# SIRUP, a toolkit for spatial B and T cell receptor repertoires, reveals differences between normal and ectopic germinal centers in myasthenia gravis

**DOI:** 10.64898/2026.11.28.768937

**Authors:** Hunter J. Melton, Chinmay M. Vaidya, Apekshya Panda, Jessie J. Fielding, Elizabeth Sergison, Fred W. Kolling, Kevin C. O’Connor, Kenneth B. Hoehn

**Author notes:** Corresponding author November 28, 2026. These authors contributed equally (Chinmay M. Vaidya, Apekshya Panda).

## Abstract

B and T cells are critical components of the adaptive immune system and function by recognizing molecular structures through genetically diverse receptors. Sequencing of B and T cell receptors (BCRs/TCRs), often called adaptive immune receptor repertoire (AIRR) sequencing, is essential for studies identifying and tracking B/T cell clones. New spatial AIRR (spAIRR) technologies can recover AIRR sequences alongside spatial transcriptomics in 2D tissue sections, revealing clonal organization within tissues. However, spAIRRseq lacks a unified framework for reconstructing receptor sequences from noisy long-reads, and analyzing repertoire diversity, organization, and evolution in conjunction with gene expression across space. Here, we present SIRUP (Spatial Immune Receptor Utilities Package), an R package for processing, analyzing, and visualizing spAIRR and spatial transcriptomics data. SIRUP constructs and annotates receptor sequences from spAIRR reads, combining spAIRR and transcriptomic data into unified objects, and provides tools for spatial repertoire analysis. We use SIRUP to characterize thymic ectopic germinal centers (eGCs) from a patient with myasthenia gravis (MG). Using normal GCs in tonsils as a control, we demonstrate that thymic eGCs have broadly similar transcriptional programs but feature a strong interferon response signature. Further, thymic eGC B and T cell clones are more expanded and less likely to migrate between GCs. Lastly, integrating the data with longitudinal bulk BCR sequencing identifies thymic eGC B cell clones that persist in peripheral blood one year after thymectomy. Together, these findings establish SIRUP as a comprehensive framework for spAIRR analysis and reveal distinct patterns of clonal organization and evolution in MG.

## 1 Introduction

Adaptive immune responses are orchestrated by B and T cells within spatially organized tissue environments. B cells and T cells primarily function through somatically diverse B and T cell receptors (BCRs/TCRs) which in B cells bind to whole molecules (antigen) and can be secreted as antibodies, and in T cells bind to peptide:MHC complexes. BCRs and TCRs are formed by somatic V(D)J recombination, which creates a permanently rearranged genomic loci encoding each receptor. During immune responses, activated B and T cells proliferate to produce clones, which are sets of B or T cells that trace their ancestry back to a common naive cell. In this way, BCR and TCR sequences provide a molecular record of antigen specificity, clonal identity, expansion, and evolution. In secondary lymphoid organs such as lymph nodes and tonsils, germinal centers (GCs) form as specialized microanatomical structures where B cells undergo affinity maturation, a Darwinian evolutionary process of proliferation, AID-driven somatic hypermutation (SHM) of the BCR, and selection based on affinity to their target antigen. This process is orchestrated by T follicular helper cells. Selected B cells can either undergo additional rounds of SHM or differentiate into memory B cells or antibody-secreting plasma cells (Victora and Mesin 2014; Victora and Nussenzweig 2022). Although GCs share a common structural organization, individual GCs can contain multiple competing B cell clones, and individual clones can be found in multiple GCs. Fully characterizing these responses requires data that preserve both the BCR/TCR sequences needed to define lymphocyte clones and the spatial context in which they expand, evolve, and interact.

Spatial transcriptomics has transformed tissue biology by enabling transcriptome-wide RNA expression to be mapped to 2D coordinates on tissue sections (in situ), revealing cellular neighborhoods, tissue architecture, and local gene-expression programs (Ståhl et al. 2016; Tian et al. 2023). However, existing spatial transcriptomics methods do not typically recover adaptive immune receptor sequences. Spatial barcodes are usually ligated onto the 3’ end of mRNA transcripts, and BCR/TCR variable regions are located on the 5’ end, making them inaccessible with standard spatial transcriptomic short-read sequencing. Conversely, adaptive immune receptor repertoire sequencing (AIRR-seq) and its associated analysis frameworks have been developed largely for bulk and single-cell data where spatial coordinates are not available (Rubelt et al. 2017; Vander Heiden et al. 2018). Recent spatial AIRR-seq (spAIRR) technologies directly address this gap by recovering spatially-resolved immune receptor sequences together with gene expression, thereby enabling analyses of BCR and TCR repertoires in situ (Engblom et al. 2023; Liu et al. 2022; Hudson and Sudmeier 2022; Benotmane et al. 2023; Zhao et al. 2025; Jiang et al. 2026).

Despite its potential, spAIRR data processing and analysis presents multiple challenges currently unaddressed by existing computational tools. Fundamentally, BCRs and TCRs are unlike every other gene because they are genetically distinct among B and T cells. This makes spAIRR processing and analysis incompatible with more general spatial transcriptomic pipelines, just as single cell AIRR analysis requires distinct pipelines (Hoehn et al. 2022; Sturm et al. 2020; Yang et al. 2025; Suo et al. 2024) from more general single cell analysis of other genes (Hao et al. 2023; Wolf et al. 2018). Furthermore, multiple existing spAIRR technologies (Engblom et al. 2023; Liu et al. 2022; Benotmane et al. 2023; Zhao et al. 2025; Jiang et al. 2026) utilize long-read Pacific Biosciences (PacBio) (Hon et al. 2020) or Oxford Nanopore Technology (ONT) sequencing (Jain et al. 2018). These technologies utilize unique read structures and generate error profiles that make existing pipelines for short-read AIRR sequencing inappropriate for demultiplexing, assembling, and annotating spAIRR reads. Many spAIRR technologies separate BCR heavy/light chains and TCR beta/alpha chains, which must be re-paired computationally for paired chain analyses. Finally, existing downstream AIRR analysis and visualization pipelines (Vander Heiden et al. 2014; Gupta et al. 2015; Hoehn et al. 2022; Yang et al. 2025) are not designed for spatial sequencing data. Some recently developed tools address a subset of these problems individually; for example, both RAD(Vaidya et al. 2026) and LongAIRR (Schuck et al. 2026) enable demultiplexing and assembly of noisy, long-read spAIRR data. Other tools like Repair and SPaCeD can infer heavy-light chain pairing from spAIRR data(Engblom et al. 2023; Liu et al. 2026). However, there are currently no tools supporting end-to-end integrated analysis and visualization of spAIRR and spatial transcriptome data. To address this gap, we introduce the Spatial Immune Receptor Utilities Package (SIRUP), an R toolkit for processing, visualizing, and analyzing spAIRR data. SIRUP binds disparate aspects of spatial AIRR and transcriptome analysis into a single, coherent framework. For pre-processing and demultiplexing spAIRR data, SIRUP interfaces with long-read processing tools such as RAD (Vaidya et al. 2026) and LongAIRR (Schuck et al. 2026). For spatial transcriptomics data, SIRUP interfaces with Seurat (Hao et al. 2023). For downstream AIRR analyses such as identifying clones, quantifying clonal diversity, and building B cell lineage trees, SIRUP interfaces with the Immcantation framework (Vander Heiden et al. 2014; Ye et al. 2013; Nouri and Kleinstein 2018; Hoehn et al. 2022). By combining these distinct data modalities into a single framework, users can map AIRR sequences to spatial coordinates, visualize B and T cell clones in their 2D histological context, quantify clonal localization within particular regions and connections to other compartments, calculate spatial statistics on the (co-)organization of clones and genes, and map B cell lineage trees to 2D coordinates to understand clonal migrations. SIRUP provides an end-to-end connection between raw spAIRR data, spatial transcriptomes, and biological interpretation.

We demonstrate the power of SIRUP by using it to compare B and T cell repertoires in canonical GCs within a human tonsil and ectopic GCs (eGCs) within the thymus of a patient with myasthenia gravis (MG). MG is an autoimmune disease caused by autoantibodies that disrupt signaling in the neuromuscular junction, most commonly by binding to the nicotinic acetycholine receptor (AChR) (Rødgaard et al. 1987; Gilhus et al. 2019; Ye et al. 2024). The thymus, normally a site of T cell development, is critically involved in AChR MG pathology and frequently contains eGCs (Weis et al. 2018) in a subset of patients with AChR MG. Beyond MG, eGCs in other tissues (Vinuesa et al. 2009) are associated with multiple autoimmune disorders (Vinuesa et al. 2009; Weyand and Goronzy 2003), as well as responses to tumors (Schumacher and Thommen 2022; Playoust et al. 2023). Prior work has implicated thymic eCCs with the development and maintenance of autoreactive B cell responses in MG (Schönbeck et al. 1992; Sims et al. 2001), as well as shown that they support BCRs with normal signatures of SHM and selection (Sims et al. 2001; Vrolix et al. 2014). However, how thymic eGCs spatially organize their B and T cell clones, how they connect to immune populations in the periphery, and how each of these components differs from normal GC reactions remains poorly understood. Using SIRUP, we compare eGCs in a newly generated spAIRR dataset of thymus sections from an AChR MG patient and standard GCs from a published spAIRR data from a human tonsil. We use SIRUP to identify increased interferon signatures in eGCs, as well as large B and T cell clonal expansions with reduced migration among eGCs compared to tonsillar GCs. Finally, we combine this spAIRR data with longitudinal bulk BCR sequences to understand how and when these B cell clones within eGCs escape to the periphery and persist after thymectomy. In all, SIRUP provides a powerful and unified toolkit for transforming spAIRR data into biological insights.

## 2 Results

### 2.1 SIRUP overview and workflow

SIRUP provides a comprehensive framework for integrating and analyzing spAIRR and spatial transcriptomic data (Fig. 1). SIRUP ingests demultiplexed BCR and TCR sequences from RAD (Vaidya et al. 2026) or LongAIRR (Schuck et al. 2026), and then annotates long-reads with IgBLAST (Ye et al. 2013). Then, to construct consensus BCR and TCR sequences, SIRUP clusters sequences within unique molecular identifier (UMI)-defined groups (i.e., sequences that come from the same molecule), and aligns clusters and builds consensus sequences with pRESTO (Vander Heiden et al. 2014). The UMI-based consensus sequences are then clustered within spatial IDs and aligned. Finally, consensus BCR and TCR sequences are built, annotated with IgBLAST, and a standard AIRR-formatted TSV file containing BCR and TCR sequences with associated spatial IDs is output. SIRUP then combines the spatially-resolved BCRs and TCRs with a Seurat spatial gene expression object (Hao et al. 2023) into a SIRUP object. The SIRUP object contains a Seurat object with gene expression count matrices, an AIRR table of receptor sequences, metadata, and a list of objects from downstream analyses. SIRUP links each BCR or TCR to its tissue location and associated gene expression through its spatial barcode. A single SIRUP object may contain multiple tissue sections, as well as associated AIRR-seq data from other tissues or time points. SIRUP interfaces with Immcantation, which facilitates standard AIRR analyses within the object. For example, users can identify clones with Scoper (Nouri and Kleinstein 2018) and reconstruct B cell lineage trees with Dowser (Hoehn et al. 2022). Additionally, users can visualize the locations of sampled BCRs and TCRs over H&E images concurrently with spatial gene expression, plot spatially-resolved B cell lineage trees, and annotate regions of interest such as GCs on H&E images using spatial gene expression as a guide. SIRUP assigns each spot and receptor sequence to annotated regions, which allows users to compare receptor abundance, clonal diversity, and gene expression within and among regions (Fig. 1, bottom right). SIRUP also enables common spatial statistical analysis such as autocorrelation and bivariate correlation for gene expression and BCRs and TCRs. SIRUP is fully compatible with long-read sequencing data from distinct sequencing platforms, including both PacBio (Hon et al. 2020) and ONT (Jain et al. 2018). SIRUP is freely available to the community at https://github.com/hoehnlab/SIRUP with documentation and tutorials.

**Figure 1:**
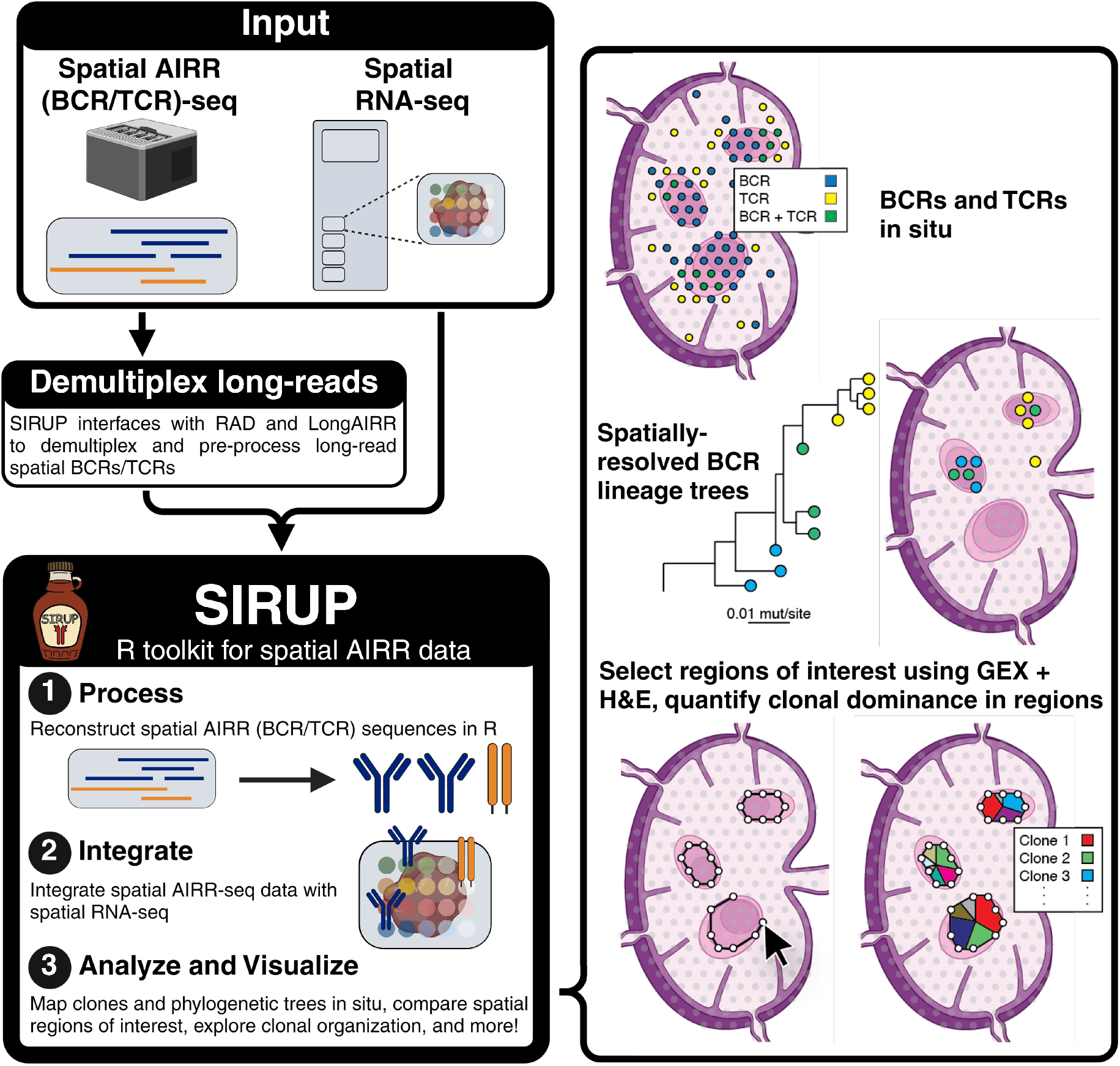
Overview of SIRUP, an R toolkit for spatial AIRR-seq data. SIRUP interfaces with RRAD and LongAIRR to demultiplex and pre-process sequences. SIRUP has three stages. (1) Process: SIRUP reconstructs spatially-resolved BCR and TCR consensus sequences from demultiplexed long-read data using pRESTO and annotates them using IgBLAST, outputting airr.tsv-style data. (2) Integrate: SIRUP maps each AIRR sequence in situ and combines with spatial GEX data via the SIRUP object. (3) Analyze and visualize: SIRUP provides functions to analyze data, including spatial autocorrelation and bivariate colocalization. SIRUP also provides functions to visualize GEX, AIRR, and both over tissue (top), as well as interface with Dowser to plot BCR lineage trees over tissue (middle). Users can annotate regions of interest, such as germinal centers, on H&E images using GEX as a guide (bottom left), then perform AIRR and transcriptomic analyses within and among these regions (bottom right). Created in BioRender https://BioRender.com/57zxeg0.

### 2.2 Thymic eGCs in myasthenia gravis are enriched for interferon-stimulated genes

To determine whether MG thymic eGCs preserve the structure and organization of canonical GCs in secondary lymphoid organs, we used SIRUP to analyze spatial gene expression (GEX) data from the thymus of a patient with AChR MG and a published spAIRR dataset from a human tonsil (Engblom et al. 2023). Spatial GEX and spAIRR data from the MG thymus sample were generated using a combination of 10X Visium and long-read ONT sequencing. This patient was enrolled in the MGTX trial (Wolfe et al. 2016) and included as THY2 in Jiang et al. (2020). Two thymus sections were sequenced using the 10X Visium spatial transcriptomics platform, from which a portion of the cDNA library was enriched for BCR/TCR transcripts and sequenced using ONT long-read sequencing (Singh et al. 2019). Long-reads were demultiplexed using RAD (Vaidya et al. 2026) then processed with SIRUP.

As a control representing canonical GCs, we used a published dataset of 10X Visium and long-read PacBio spAIRR from six sections of a human tonsil (Engblom et al. 2023). To increase power for gene expression analyses, we included one thymus section each from two MG patients and one tonsil section each from two donors with only spatial GEX (Massoni-Badosa et al. 2024) (Yasumizu et al. 2024). We used the single-cell RNA-seq atlases from the same tonsil (Massoni-Badosa et al. 2024) and MG thymus (Yasumizu et al. 2024) studies as references for cell-type deconvolution. These combined datasets provide the means to compare eGCs and normal GCs transcriptionally.

Tertiary lymphoid structures such as eGCs vary in size and complexity from loose aggregates to highly organized structures resembling normal GCs (Schumacher and Thommen 2022; Playoust et al. 2023). To determine the level of organization in thymic eGCs in MG, we first compared spatial gene expression in thymic eGCs to tonsil GCs. Spatial gene expression showed that both tonsil and MG thymus contained localized B cell follicles with expression of B cell marker *MS4A1* (*CD20* ), GC B cell marker *AICDA* (Muramatsu et al. 1999) which encodes the protein AID that induces BCR mutation, and corresponding T cell expression of *CD3E* in between follicles (Fig. 2a). To quantify spatial organization, we computed Moran’s I for follicular marker genes across all sections using SIRUP. In both tonsil and thymus, follicular B and T cell markers *MS4A1* and *CD3E* showed clear positive spatial autocorrelation, confirming that these transcripts are clustered into follicular structures rather than diffusely distributed (Fig. S1). In fact, the spatial autocorrelation for *MS4A1* and *CD4* was significantly higher in thymus than in the tonsil (FDR-adjusted *P* = 0.04, Wilcoxon rank-sum test). *AICDA* and *PDCD1* did not show significantly different autocorrelation between tissues. To further interrogate transcriptional profiles within GCs, we used expression of these marker genes along with paired H&E images to annotate 24 thymic eGCs and 165 tonsil GCs with SIRUP (Fig. 2b, Fig. S2). Of these, 19 and 154 GCs were annotated in the spAIRR datasets and the remaining 5 and 11 were annotated in the spatial GEX only datasets. Using these annotations, we isolated gene expression within GCs and aggregated these data into distinct pseudobulk profiles for each tissue, then computed the pairwise Pearson correlations for all highly variable genes (Fig. 2c). This revealed that tonsillar GCs and thymic eGCs were highly similar transcriptionally (*r* = 0.89), much more so than tonsillar GC vs. thymic medulla or cortex (*r* = 0.72, 0.73 respectively) or thymic eGC vs. tonsillar non-GC (*r* = 0.65). Thus, for these data, thymic eGCs more closely resemble tonsillar GCs than would otherwise be expected compared to other tissues, indicating that broad GC transcriptional profiles are conserved in eGCs. Together, this reflects that thymic eGCs are spatially organized immune microenvironments, like GCs found in secondary lymphoid organs, rather than sets of diffuse B cell infiltrates, and that they share much of the same transcriptional profile of canonical GCs.

**Figure 2:**
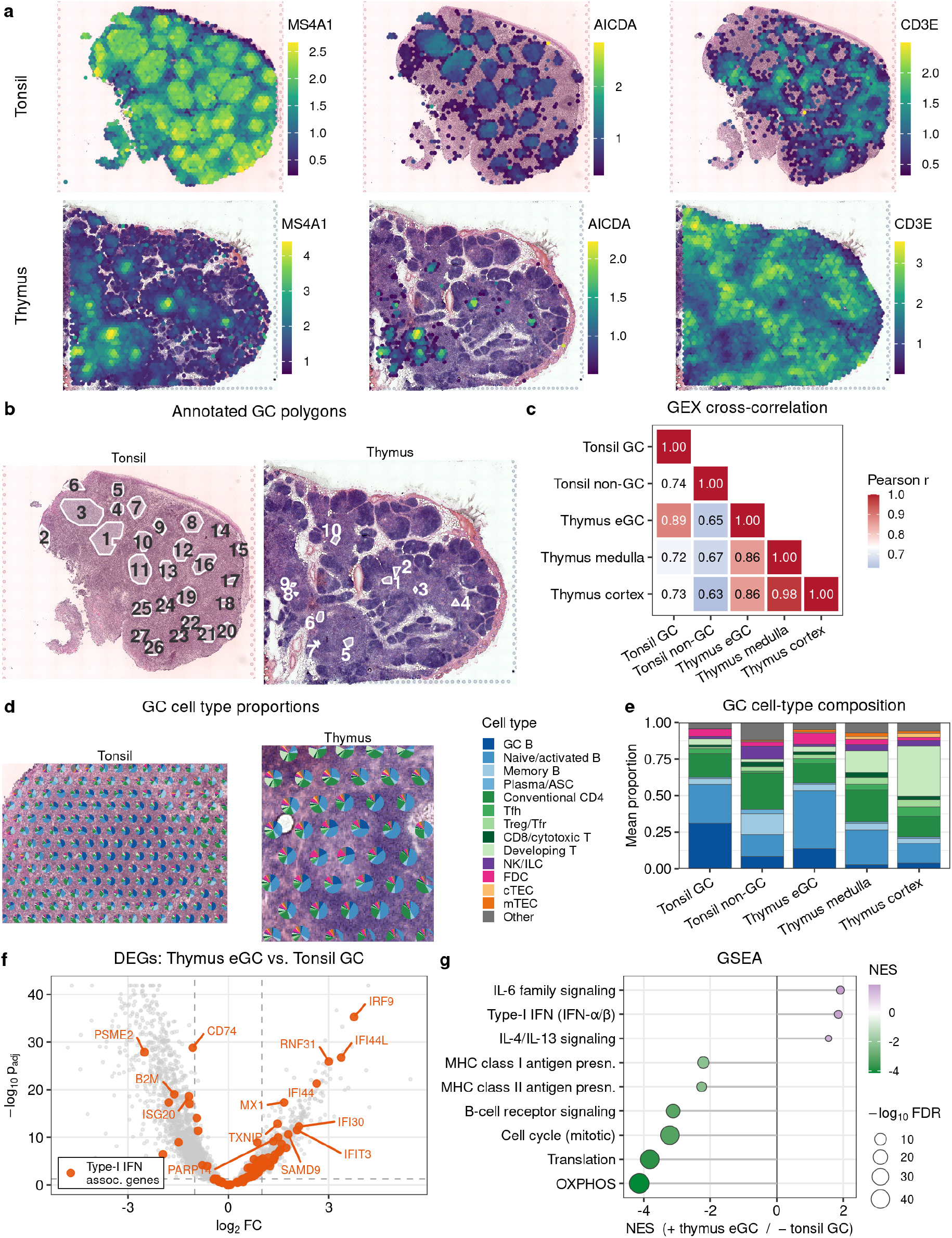
Spatial transcriptomics reveals similarities and differences between transcriptional profiles of ectopic germinal centers (eGCs) in MG thymus and germinal centers (GCs) in tonsil. One representative section from each of tonsil (Tonsil 12) and thymus (Thymus 1) is shown. **(a)** Spatial gene expression of key marker genes MS4A1 (CD20) for B cells, AICDA for germinal centers, and CD3E for T cells in representative tonsil (top) and thymus (bottom) sections. Displayed spatial gene expression was imputed with ALRA and log-normalized for better visualization. **(b)** Annotated GC polygons over tonsil and thymus H&E images. **(c)** Correlation of pseudobulked gene expression for highly variable genes between tonsil GC and non-GC, and thymus eGC, medulla, and cortex. **(d)** Estimated cell-type proportions per spot using cell2location, shown as pie charts per spot over H&E images zoomed in to feature one GC. Myeloid cells and stromal cells are collapsed into the other category. **(e)** Mean cell-type composition per annotated tissue section. P comes from a section-level PERMANOVA on CLR-transformed cell-type compositions. **(f)** Pseudobulk differential expression between tonsil GCs and thymic eGCs using limma-voom over annotated GCs with section as replicate. Positive log_2_ FC (log_2_ fold change) indicates higher expression in thymus eGCs. The MSigDB hallmark type-I IFN gene set is highlighted in orange. **(g)** Gene-set enrichment analysis on differentially expressed genes in thymic eGCs vs. tonsil GCs. A manually curated set of Reactome pathways that focuses on inflammatory cytokine signaling and cell cycling and division is presented.

Next, we examined whether the cellular composition of the thymic eGCs was similar to tonsillar GCs. We performed cell-type deconvolution using cell2location (Kleshchevnikov et al. 2022) to estimate the proportion of distinct cell types at individual spots. We then used SIRUP to isolate gene expression and deconvolved cell types within annotated GCs (Fig. 2d). While GCs in both tissues contained GC B cells (GCB), T follicular helper cells (Tfh), and follicular dendritic cells (FDC), the relative mixture of cell types differed significantly between thymic and tonsillar GCs (PERMANOVA on per-section composition with CLR-transformed proportions, *P* = 0.026) (Fig. 2e, Fig. S3). In particular, tonsil GCs had a higher mean GC B cell fraction than thymic eGCs (0.311 vs 0.137), whereas thymic eGCs had a higher mean naive/activated B cell fraction (0.395 versus 0.264). FDC and Tfh proportions were very similar. Overall, thymic eGCs contain the main cellular ingredients of GCs, but their compositions were skewed more towards naive/activated B cells than GC B cells as in tonsillar GCs.

We next explored the transcriptional differences between thymic eGCs and tonsil GCs. Differential expression analysis identified 4,160 genes whose expression differed between tissues with log-2 fold change for MG thymus compared to tonsil of at least 1 (*|* log_2_ FC(Thymus*/*Tonsil)*| ≥* 1) and FDR-adjusted *p <* 0.05. Among the differentially expressed genes, 2,927 were significantly upregulated in thymic eGCs and 1,233 in tonsil GCs (Fig. 2f). Notably, thymic eGCs featured significantly higher expression from many Type-I interferon-associated genes, including *IRF9*, *IFI44*, *IFIT3*, and *MX1*, among others. Because type-I interferon-associated expression in the thymus is a known signature of AChR-positive MG pathology (Payet et al. 2022), we directly tested this signal by creating a type-I IFN score with the aforementioned gene set and scoring all annotated GCs using UCell (Andreatta and Carmona 2021). The type-I IFN score was significantly higher in thymic eGCs than in tonsil GCs across all samples (mean 0.15 vs. 0.096, *P* = 1.5 *×* 10*^−^*^14^, Wilcoxon rank-sum test) (Fig. S4). We validated this result using single-cell RNA-seq data of thymic and tonsillar B cells (Massoni-Badosa et al. 2024; Yasumizu et al. 2024). Confirming our results, thymic GC B cells had higher type-I IFN scores than tonsil GC B cells (mean 0.074 vs. −0.002, Wilcoxon rank-sum *P <* 2.2 *×* 10*^−^*^16^), and all thymic B cells had higher module scores than all tonsillar B cells (0.161 vs. 0.086, Wilcoxon rank-sum *P <* 2.2 *×* 10*^−^*^16^). We then used gene set enrichment analysis to characterize differentially expressed genes using Reactome pathways (Fig. 2g) (Ragueneau et al. 2026). Thymic eGCs were enriched for inflammatory cytokine signaling, including type-I interferon *α/β* signaling associated genes (NES = 1.85, FDR-adjusted *P* = 1.6 *×* 10*^−^*^3^). By contrast, tonsil GCs were enriched for core germinal-center machinery, including B cell receptor signaling (NES = *−*3.12, FDR *P* = 2.5 *×* 10*^−^*^16^) and cell cycling (NES = *−*3.22, FDR = 5.4 *×* 10*^−^*^41^), among others. These gene sets represent a manually curated, non-redundant list focusing on inflammatory cytokine signaling and cell cycling and division, and full results can be found in Supplementary Table 1. Together, these results identify type-I interferons as a key component of eGCs and indicate a pro-inflammatory environment that distinguishes them from normal GCs.

### 2.3 T cells within thymic eGCs are clonally expanded and resemble T follicular helper cells transcriptionally

T cells are an important component of GC reactions, and the thymus is the site of T cell development. There, T cells undergo positive selection in the cortex and negative selection in the medulla to enable central tolerance. We used SIRUP to investigate the spatial distribution of T cell clones during their development in the cortex and medulla, as well as their distribution within thymic eGCs and tonsillar GCs. In total, we recovered 12,379 T cell receptor beta (TRB) sequences from the two thymic sections and 15,866 TRB sequences from the six tonsillar sections. TCRs were distributed across both tissues and overlapped with regions of high *CD3E* expression (Fig. 3a). In addition to thymic eGCs, we manually annotated the thymic cortex and medulla (excluding eGCs) using H&E images and transcription of marker genes (Fig. 3b). To validate these annotations, we calculated gene signature scores for thymic medulla and cortex, as well as GCs (Fig. S5). Most thymic TCRs were recovered within the cortex and medulla (4,548 and 4,013, respectively), with only 225 in eGCs. In the tonsil, 3,539 TCRs were recovered within GCs, compared to 12,327 elsewhere. TCR density was similar across thymic regions (mean TCRs per spot: 1.87 in cortex, 1.80 in medulla, 2.00 in eGCs), and higher than in either tonsil GC or tonsil non-GC compartments (1.00 and 1.11, respectively, Fig. 3c).

**Figure 3:**
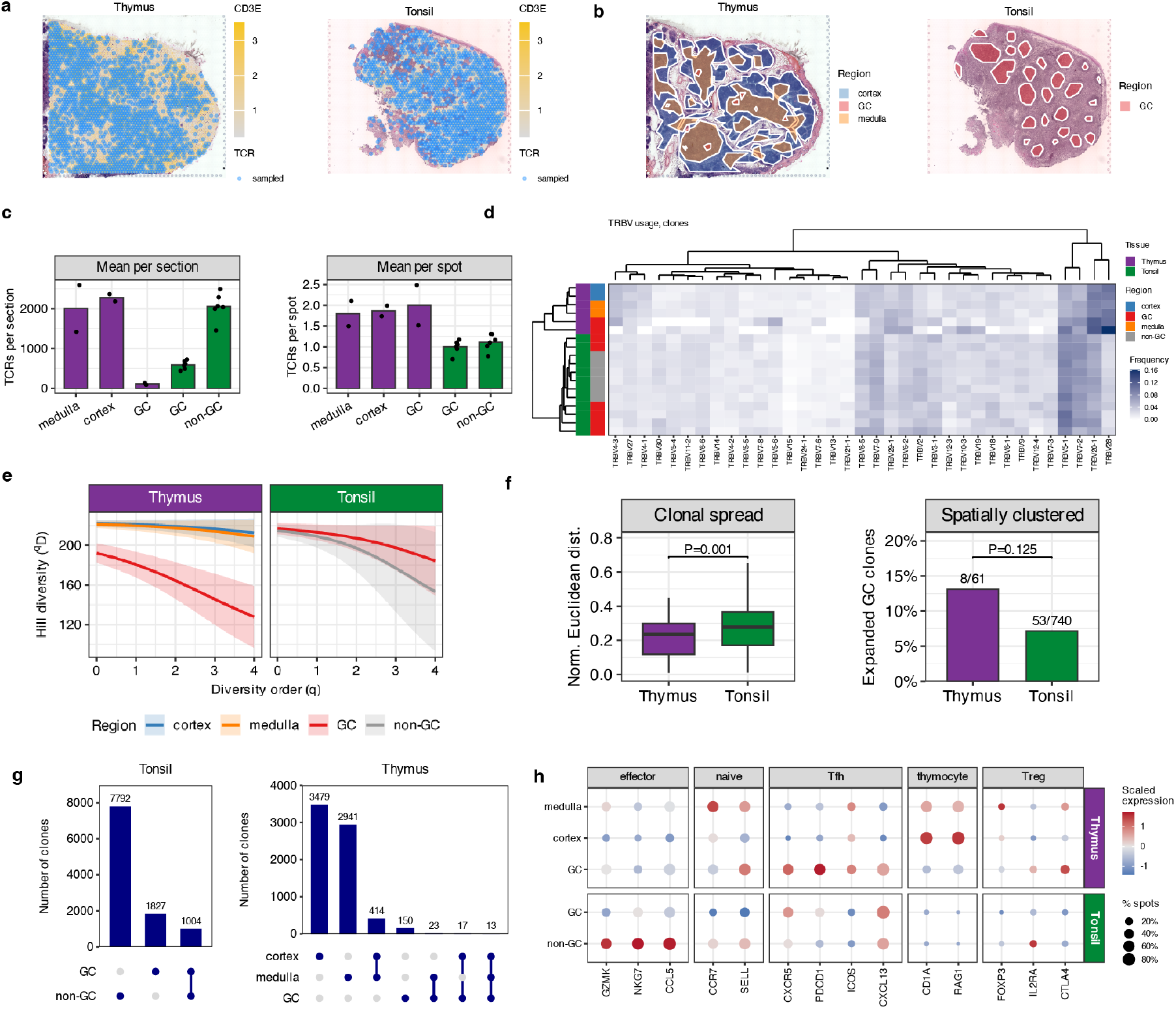
T cell repertoires in ectopic germinal centers in the myasthenia gravis thymus are less diverse and more spatially localized than in tonsillar germinal centers. **(a)** Spatial distribution of TCRs overlaid on *CD3E* expression in representative thymus (left) and tonsil (right) sections. Displayed spatial gene expression was imputed with ALRA and log-normalized for better visualization. **(b)** Annotated tissue regions over H&E images: thymic cortex, medulla, and eGCs (left) and tonsil GCs (right). **(c)** TCRs per section (left) and per spot (right) in each region. Bars show the mean across sections, and points represent individual sections. **(d)** TRBV gene usage per region and section, using one sequence per clone. Rows and columns were ordered by hierarchical clustering. **(e)** Hill diversity (left) and clonal rank abundance (right) per region. **(f)** Left: clonal spread of GC clones detected in at least two spots, defined as the mean normalized pairwise distance between spots containing the same clone (*P* by Wilcoxon rank-sum test). Right: proportion of expanded GC clones that were significantly spatially clustered by join count (*P* by Fisher’s exact test). **(g)** Clonal sharing across regions in tonsil (left) and thymus (right). **(h**) Marker gene expression in spots containing TCRs from expanded clones. Color indicates scaled mean expression, and size indicates the percentage of spots expressing each gene.

Because T cells are likely under different selective pressures in the cortex and the medulla, we investigated how TCR V and J gene usage differs across regions. Using hierarchical clustering, we found that TRBV and TRBJ gene usage clustered primarily by tissue and donor (Fig. 3d and S6). Within the thymus, V gene usage did not vary significantly among the cortex, medulla, or eGCs (PERMANOVA stratified by section, *R*^2^ = 0.55, *P* = 0.17). Consistent with this, V gene usage was highly correlated between histological regions (pairwise Spearman *ρ ∈* (0.85, 0.98), Fig. S7), with the strongest association between the thymic medulla and cortex (*ρ* = 0.98). In the tonsil, V gene usage was also highly correlated between GC and non-GC regions (Spearman *ρ* of 0.98) and was not significantly different between regions (PERMANOVA stratified by section, *R*^2^ = 0.11, *P* = 0.063). These results indicate TCR V and J genes are used consistently across the different regions of each tissue.

Large T cell clonal expansions can be indicative of immune activation, and clonally expanded CD4 T follicular helper cells are a critical component of GC reactions. We used SIRUP to investigate how T cell clonal structure varies among tissue regions by estimating T cell clonal diversity within each region. As expected, expanded T cell clones in the medulla and cortex were rare, as these are not sites of clonal expansion (Fig. 3e). Strikingly, T cell clones in thymic eGCs were much more expanded, showing significantly lower clonal diversity than the medulla and cortex (Fig. 3e). This difference was more pronounced at higher orders of diversity, which weight abundant clones more heavily, consistent with expansion of eGC clones. Interestingly, we observed similar diversity between GC and non-GC regions of the tonsil. These results indicate that thymic eGCs frequently have large clonal expansions, suggesting that T cells are an active participant in these GC reactions.

To understand whether the lower diversity of T cell clones in thymic eGCs was reflected by spatially localized clonal expansions, we calculated T cell clonal dispersion within tissue sections. Among expanded GC clones (*≥* 1 TCR in a GC and detected in at least two spots), those in thymic eGC were more compact than those in tonsillar GC (median normalized spread 0.23 vs. 0.28, *P* = 0.001, Wilcoxon rank-sum test, Fig. 3f). We then calculated the spatial autocorrelation of T cells within expanded GC clones using the join-count statistic, which measures spatial autocorrelation for binary and count data (Cliff and Ord 1973) and found that a higher proportion of thymic eGC clones were clustered than tonsil GC clones, though not significantly so (8/61, 13%, vs. 53/740, 7%, *P* = 0.13 by Fisher’s exact test). Furthermore, we found that expanded thymic eGC clones were significantly less likely to be found across multiple GCs than were tonsil GC clones (2/88, 2.3%, vs. 373/1,115, 33.5%, Fig. 3g). These results indicate that thymic eGC T cell clones are less widely spread within and among GCs than their tonsillar counterparts.

To characterize the types of T cells expanding in different regions, we compared marker gene transcription in spots containing TCRs from expanded clones (Fig. 3h). Thymic eGCs showed the strongest T follicular helper signature (*PDCD1*, *CXCR5*, *CXCL13* ), with the tonsil GCs displaying a similar, but weaker, signal. Thymocyte markers (*CD1A*, *RAG1* ) were most strongly expressed in the cortex, with a combination of naive and Treg signals (*CCR7* and *FOXP3* ) in the medulla, and effector/cytotoxic genes (*GZMK*, *NKG7*, *CCL5* ) expressed mostly in tonsil non-GC regions. While Visium spots contain several cells and may reflect more than just the T cells expressing clonally expanded TCRs, our observations suggest eGC clones occupy T follicular helper cell niches, consistent with expanded T follicular helper clones supporting B cell affinity maturation in eGCs.

Together, these results show that thymic eGCs harbor more clonally expanded T cell repertoires than surrounding thymic tissue. Compared with conventional tonsillar GCs, thymic eGC clones are spatially restricted and less likely to span multiple GCs, suggesting that thymic eGCs form relatively isolated niches. The enrichment of T follicular helper-associated expression within these regions indicates that these expanded T cell clones likely contribute to eGC activity.

### 2.4 B cells within thymic eGCs are clonally expanded, spatially concentrated, and enriched for autoimmune-associated IGHV genes

B cell affinity maturation is a central function of GC reactions, so we next used SIRUP to investigate B cell clonal expansion and SHM within eGCs and tonsillar GCs. In total, we recovered 9,906 BCRs from the two thymic sections and 36,529 from the six tonsil sections. All annotated GCs contained sampled BCR sequences (Fig. 4a, 4b). The median number of distinct BCRs per GC was 19 in thymus and 33.5 in tonsil (Fig. 4b), but thymic eGCs were denser, with a median of 3.75 distinct BCRs per spot compared to 1.63 for tonsil. Clonal expanson of B cells is an important aspect of GC reactions. Here, we find that while both thymic eGCs and tonsil GCs tend to be polyclonal, Shannon diversity was significantly lower in thymic eGCs than in tonsil GCs (2.22 vs. 3.03, *P* = 1.5 *×* 10*^−^*^5^, Wilcoxon rank-sum test, Fig. 4h). Thus, B cell clones are more clonally expanded within thymic eGCs than in the tonsillar GCs.

**Figure 4:**
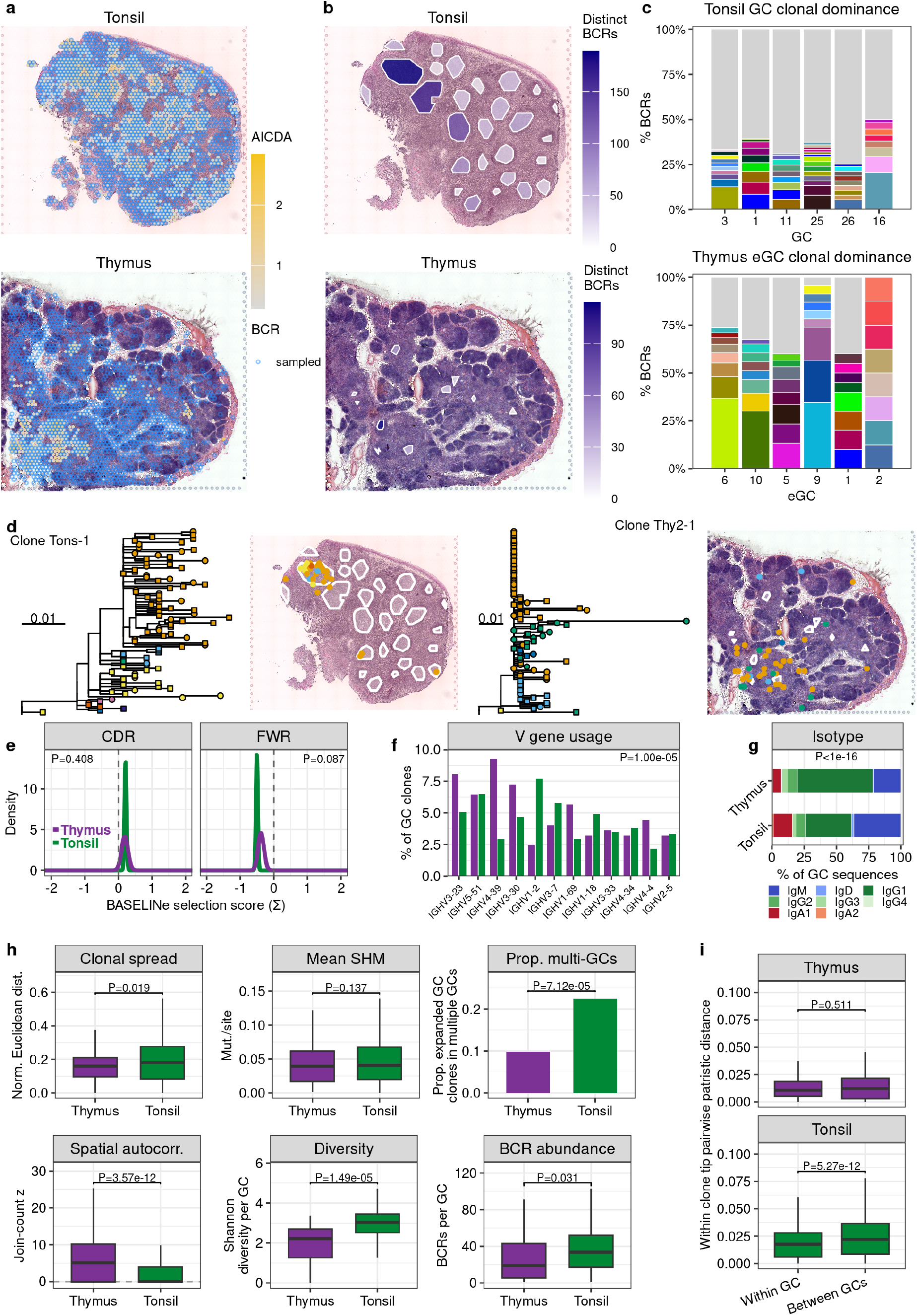
Ectopic germinal centers in the myasthenia gravis thymus are clonally diverse and demonstrate active affinity maturation, but have altered clonal dynamics compared to canonical GCs in the tonsil. **(a)** Spatial BCR + AICDA expression in representative tonsil (top) and thymus (bottom) sections. Displayed spatial gene expression was imputed with ALRA and log-normalized for better visualization. **(b)** Annotated germinal centers (GCs) in tonsil and thymus, shaded by the number of distinct BCRs. **(c)** Clonal composition of largest GCs per representative tissue sample. Colored sections of bars represent the eight largest clones per GC, and colors are consistent within tissue. Grey sections of bars represent all smaller clones. **(d)** Spatial lineage trees showing evolving clones in the tonsil (left) and thymus (right). In the trees, tips plotted as circles are in the corresponding tissue sample plotted adjacent to the tree, and tips plotted as squares are in other samples. **(e)** Posterior distributions of BASELINe selection scores of clonal consensus sequences from each GC clone, calculated separately for CDR and FWR regions. Values less than zero indicate purifying selection and values greater than zero indicate diversifying selection. **(f)** Heavy chain V-gene usage in GC clones in thymus and and tonsil. The difference in usage was tested using Fisher’s exact test. Top 12 most common V genes are displayed. **(g)** Constant region C gene (isotype) usage in GC sequences in thymus and and tonsil. The difference iwas tested using Fisher’s exact test. **(h**) Comparisons between thymus eGCs and tonsil GCs described from left-to-right, top-to-bottom. Clonal spread, the mean normalized Euclidean distance of all pairs of sequences in the same clone in the same tissue section. Mean somatic hypermutation (SHM) for each clone. Proportion of expanded GC clones in multiple GCs. *P* -value was determined with Fisher’s exact test. Spatial autocorrelation of expanded clones, calculated as the join-count z-statistic for each clone in in each section where it is present. If a clone is present in multiple sections, its z-statistic is reported as the mean of the calculated z-statistics in each section. Shannon diversity measured in each GC. BCR abundance in each GC. All *P* -values were determined using the two-sided Wilcoxon rank-sum test, except where specified. **(i)** Within-clone patristic distance between BCR tip pairs in the same GC vs. different GCs in the same sample. P is calculated from a linear mixed model (patristic dist. *∼* same or different GC + (1*|* clone)).

SHM and antigen-driven selection are also central features of B cell maturation in germinal centers (Victora and Nussenzweig 2022). Clones in thymic eGCs show signatures of local evolution (Fig. 4d), with reconstructed phylogenetic trees showing clonally related cells with varying levels of SHM in and around eGCs, similar to GCs in the tonsil. For all GC clones with *≥* 1 BCR in a GC the median SHM was 0.039 mutations/nt in thymus and 0.040 mutations/nt in tonsil (Fig. 4h), strikingly similar. To compare signatures of antigen-driven selection, we used BASELINe (Yaari et al. 2012) to quantify the ratio of replacement to silent mutations neutral SHM (Fig. 4e). In both tissues, BCRs had similar patterns of diversifying selection in the complementarity-determining regions (CDRs) and purifying selection in the structural framework regions (FWRs). These results show that B cells within thymic eGCs have similar signatures of SHM and selection as tonsillar GCs, suggesting these eGCs support B cell affinity maturation locally within the thymus.

Immunoglobulin variable and constant region genes are an important aspect of BCR binding specificity and effector functions. Moreover, particular IGHV genes and constant region genes have been associated with autoimmune diseases such as MG (Pham et al. 2023; Rose et al. 2022; Rødgaard et al. 1987; Lazaridis and Tzartos 2020). We found that BCR heavy chain V gene usage and found that V gene usage among GC clones within thymic eGCs was significantly different from that in tonsil GCs (*P* = 1 *×* 10*^−^*^5^, Fisher’s exact test, Figs. 4f, S8). The four genes most overrepresented in the thymic eGC clones were *IGHV3-23*, *IGHV3-30*, *IGHV4-39*, and *IGHV1-69*. Notably, *IGHV3-30* has been commonly observed in autoimmune disease (McLean et al. 2006), *IGHV3-23* has been observed in MG (Nelke et al. 2024), and *IGHV4-39* and *IGHV1-69* have specifically been observed in AChR-reactive autoantibodies in MG (Pham et al. 2023). While V gene usage influences BCR specifity and affinity, the BCR constant region determines antibody effector functions when bound. In AChR-positive MG, pathogenic autoantibodies predominantly use IgG1 and IgG3 constant regions (Rødgaard et al. 1987; Lazaridis and Tzartos 2020). Constant region usage differed significantly between GC clones in thymic eGCs compared to tonsillar GCs (*P <* 1 *×* 10*^−^*^16^ by Fisher’s exact test, Fig. 4g). B cells in thymic eGCs were more likely to use IgG1 (58.4% vs. 35.5%) than B cells in tonsil GCs. Taken together, these results show that V genes and constant regions associated with MG are overrepresented in thymic eGCs compared to tonsil GCs.

Lastly, we tested whether, like T cell clones, B cell clones within thymic eGCs were more spatially constricted than those in tonsillar GCs, using the join-count statistic. Thymic eGC clones were significantly more spatially autocorrelated (median standardized join-count 5.1 in thymus vs. *−*0.07 in tonsil, *p* = 3.6 *×* 10*^−^*^12^, Fig. 4h). Consistent with higher spatial autocorrelation, expanded thymic eGC clones were significantly less likely to be found in multiple GCs than tonsillar clones (9.8% vs. 22.5%, *P* = 7.1 *×* 10*^−^*^5^ by Fisher’s exact test, Fig. 4h). We next tested whether this spatial organization was reflected in the evolutionary relationships within clones. We constructed phylogenetic trees for all GC clones and found that, in the tonsil, BCRs in the same clone and same GC were more closely related than BCRs in the same clone in different GCs (*P* = 5.6 *×* 10*^−^*^12^ with a linear mixed model, Fig. 4i). In thymic eGC clones, clonally-related BCRs in the same eGC were not significantly more closely related than BCRs sampled in different eGCs (Fig. 4i). Together, these results indicate that thymic eGC B cell clones are typically restricted to a single eGC, and the few clones that span multiple eGCs tend not to form have spatially-segregated subclades. By contrast, tonsillar B cell GC clones are more widespread and tend to form distinct subclades in distinct GCs.

In all, these analyses show that thymic eGCs in MG contain multiple distinct B cell clones and include mutated, antigen-experienced, predominantly IgG-class-switched B cells enriched for IGHV genes associated with MG. While broad patterns of SHM and selection are similar to those in the tonsil, B cell clones in thymic eGCs are less clonally diverse, more clustered spatially, and typically isolated to individual GCs.

### 2.5 Thymic eGC B cell clones persist in the peripheral blood after thymectomy

Although thymectomy improves clinical outcomes in MG, autoreactive B cell clones may migrate from the thymus to the periphery and persist after surgery, continuing to cause symptoms. Prior work using bulk BCR sequencing has confirmed that thymus-associated B cell clones can persist in the peripheral blood after thymectomy and that their persistence is correlated with incomplete remission 1 year later (Jiang et al. 2020). To investigate the origins of these persistent B cell clones, we combined our spatial BCR sequencing with previously published bulk BCR sequences from the thymus and longitudinal peripheral blood samples of the same patient collected at the time of thymectomy and 12 months afterwards (Fig. 5a) (Jiang et al. 2020).

**Figure 5:**
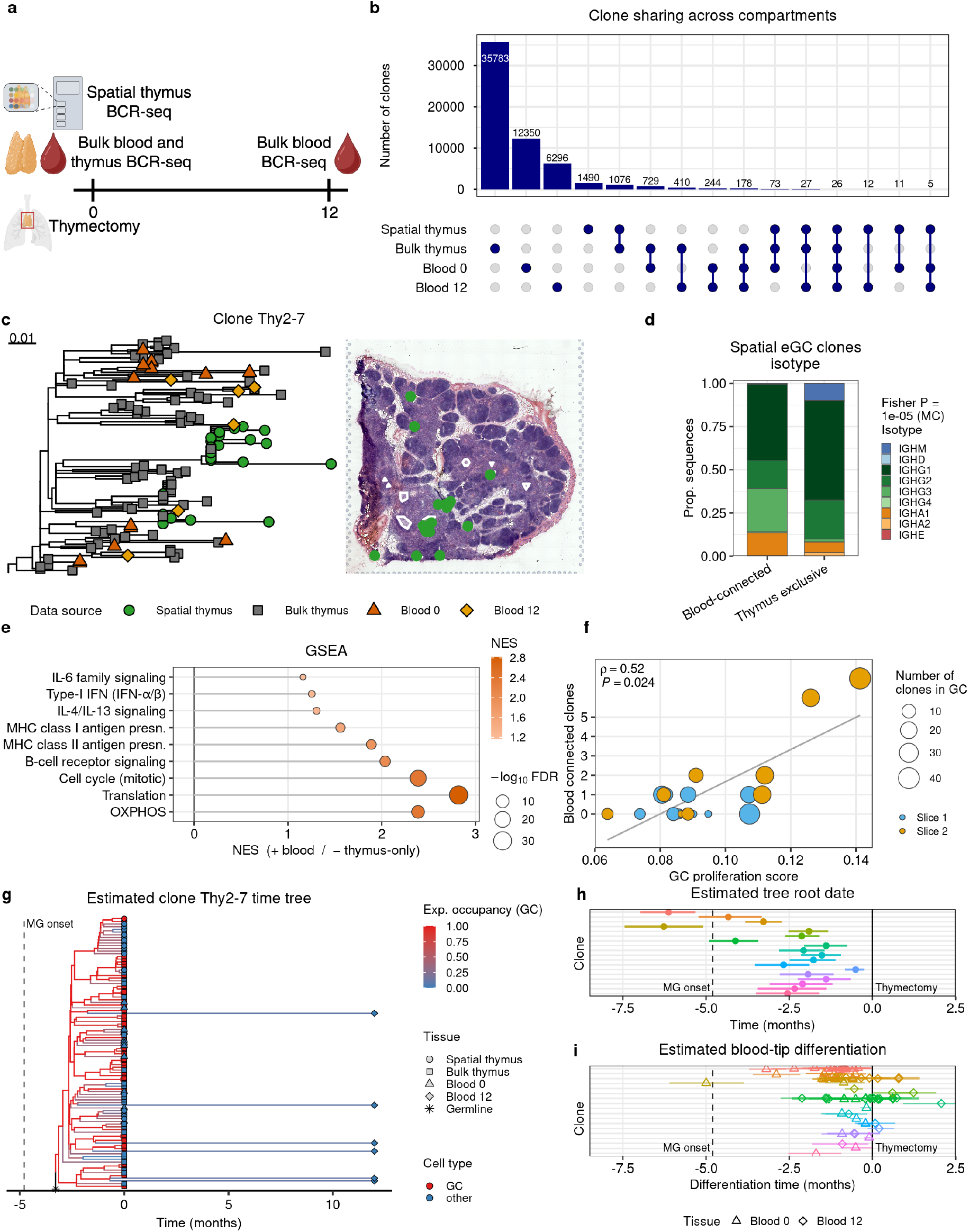
Thymic eGCs are clonally connected to blood, even 12 months post-thymectomy. **(a)** Study timeline: At the time of thymectomy, spatial BCRs from thymus, as well as bulk BCRs from thymus and blood were sequenced. Longitudinal Bulk BCRs were also sequenced from blood 12 months post thymectomy. **(b)** Clonal overlap across all four compartments (spatial thymus, bulk thymus, blood month 0, blood month 12). Bar height is the number of clones in each intersection, and filled dots below mark the compartments in that intersection. **(c)** Spatial lineage tree for clone Thy2-4. Tips were clustered by mutational distance and colored for ease of visualization, then shaped by source. Scale bar shows mut./nt. The corresponding spatial map shows BCR sequences in Thymus section 2 over the H&E image, with eGCs highlighted in blue. **(d)** Isotype composition of eGC spatial BCR sequences in clones connected to blood vs. clones only found in the thymus. *P* is calculated via Fisher’s exact test. **(e)** Gene-set enrichment analysis on differentially expressed genes in thymic eGCs that are clonally connected to blood vs. thymic eGCs that are not. A curated set of Reactome pathways is presented. **(f** ) Germinal center proliferation score within thymic eGCs vs. number of blood-connected clones. GC proliferation score is calculated as the mean Ucell score of the Hallmark E2F and G2M proliferation programs across all spots in each eGC. The grey line is a linear fit, and Spearman correlation is reported. **(g)** Time-resolved phylogenetic tree for clone Thy2-4. Tips are colored by whether or not they were sampled in a GC. Branches are colored by the proportion of the branch inferred to be a GC B cell. **(h)** Estimated root dates (clone start date) for each blood-connected eGC clone. Each dot represents the estimated root date for one clone, and the bar represents the 95% highest posterior density credible interval. **(i)** Estimated times of differentiation from the GC for all blood sequences. Colors match clones shown in i.

SIRUP supports combining BCR and TCR sequences from multiple modalities, and we used SIRUP to identify B cell clones found in both the spatial thymus BCR and bulk BCR sequence data. Of 2,720 total spatial thymus clones, 1,202 (44%) were also detected in the bulk thymus BCR data, and only 154 (5.7%) were detected in blood at month 0, month 12, or both (Fig. 5b). Of all spatial thymus clones, 26 (1%) spanned all four samples (Fig. 5b). This indicates that only a small fraction of thymic B cell clones are detectable in the peripheral blood. One such clone detectable in both thymic eGCs and peripheral blood at both timepoints is shown in (Fig. 5c). As a validation, we clonally clustered the spatial thymus BCRs and the bulk thymus BCRs with bulk thymus BCRs from another patient (THY3 in Jiang et al. (2020)) with MG (Fig. S9). We observed high overlap between the spatial and bulk thymus BCRs from the same patient, 67.8% of expanded clones in the spatial thymus BCRs were also observed in the bulk thymus BCRs. We observed very little overlap between the spatial thymus BCRs and the bulk thymus BCRs from the other patient, only 0.9%. Thus, we are able to detect clones that span both the spatial and bulk BCR datasets at much higher rates than we would expect by random chance.

We next tested whether blood-connected eGC clones were more likely to use constant regions and IGHV genes associated with MG. We found that blood-connected clones were significantly more likely to use IgG3 (25% vs. 2%), which one of the predominant subclasses of pathogenic anti-AChR autoantibodies (Rødgaard et al. 1987) (*P* = 1 *×* 10*^−^*^5^, Fisher’s exact test with Monte Carlo approximation, Fig. 5d). Furthermore, four of the six largest blood-connected eGC clones used V genes that have been observed in MG or autoreactivity (*IGHV1-69*, *IGHV3-23*, and *IGHV4-39* ) (Nelke et al. 2024; Bashford-Rogers et al. 2018) (Fig. S10). Together, these results indicate that blood-connected eGC clones are class-switched, particularly to *IgG3* and preferentially use V-genes observed in MG autoantibodies.

An important advantage of this cross modality approach is that it allows us to determine not just whether thymic eGCs are connected to B cell clones in the blood, but which eGCs are connected to the blood. Surprisingly, we found that only about half (10/19) of eGCs contained B cell clones that were detected in the peripheral blood. To understand why, we compared pseudobulk gene expression profiles of the 10 blood-connected eGCs to the 9 eGCs confined to the thymus. We conducted gene-set enrichment analysis on differentially expressed genes between the blood-connected and thymus-confined eGCs and examined the same manually-curated set of results as previously (Fig. 2g, full results are in Supplementary Table 2). Notably, all six pathways that were higher in tonsil GCs than thymic eGCs were significantly upregulated in the blood-connected eGCs, particulary translation and cell cycling (Fig. 5e). The three cytokine-signaling programs enriched in thymic eGCs relative to tonsil GCs (IL-6 family, IL-4/IL-13, and type-I interferon signaling) were slightly enriched in the blood-connected eGCs, but not significantly so. To explore this further, we scored each spot in all eGCs for a GC proliferation program, using the union of the MSigDB hallmark E2F_TARGETS and G2M_CHECKPOINT gene sets (Liberzon et al. 2015), then averaged the score over the spots of each eGC to calculate a proliferation score. Using this score, we found that the number of blood-connected clones within an eGC was significantly associated with this proliferation score (Spearman *ρ* = 0.52, *P* = 0.024, Fig. 5f). These results indicate that, compared to eGCs not connected to the peripheral blood, eGCs containing B cell clones in the peripheral blood had gene programs more typical of normal, cycling GCs.

A recently developed method, TyCHE, can estimate time-resolved phylogenetic trees of B cell clones in which branch lengths represent calendar time rather than mutations (Fielding et al. 2026). Given assumptions about how quickly SHM occurs within GCs, these trees provide model-based estimates of when GC reactions began and when cell differentiation events occurred. We used TyCHE to estimate when blood-connected eGC clones began affinity maturation and when they exported cells to the blood (Fig. 5g). Because only a single timepoint was available for thymic B cells, we assumed B cell clones within thymic GCs evolved at the same rate previously estimated for GC B cells (4.9 *×* 10*^−^*^3^ mut/nt/week, (Fielding et al. 2026)). We first used TyCHE to estimate the root date of each lineage, representing the time that each clone began undergoing affinity maturation, and compared that date to the patient’s reported duration of MG before thymectomy (0.4 years, Fig. 5h). B cell clones causing symptoms are more likely to have begun prior to the reported date of onset. Interestingly, most eGC clones initiated after that date (mean = 2.7 months before thymectomy, standard deviation = 1.6 months), indicating that new eGCs likely form continuously through time. However, two of eighteen clones did have root dates prior to disease onset, and two other clones had a 95% Bayesian highest posterior density interval overlapping the date of onset. We next used TyCHE to estimate the time of differentiation from the eGC for B cells sampled in the blood (Fig. 5i). We found that cells differentiated from the eGCs across a relatively wide timeframe, suggesting that B cells are continuously being produced by eGCs and migrating to the blood, generally most of the time between the root date of each clone and the time of thymectomy. Together, these results suggest that formation of eGCs is a continuous process, and that some eGCs date back to the estimated date of MG onset in this patient. Further, these results suggest that these eGCs continuously export B cells to the periphery, including those that persist beyond thymectomy.

These results show that a small set of proliferative, class-switched thymic eGCs contain B cell clones that are connected to long-lived B cells to the peripheral blood that can persist for at least 12 months after thymectomy. These exported clones favor V and C genes enriched in some autoimmune diseases, particular MG (Nelke et al. 2024; Bashford-Rogers et al. 2018; Rødgaard et al. 1987), and come from eGCs that transcriptionally resemble canonical tonsillar GCs. This supports a model where autoreactive clones develop in transcriptionally typical eGCs in the thymus, which are then exported and create the potential for relapse post-thymectomy via a memory response from the circulating repertoire (Jiang et al. 2020).

## 3 Discussion

Spatial transcriptomic and spAIRR sequencing data have the potential to reveal the structural and spatial organization of the adaptive immune system, both in proper functioning and immune pathologies. However, this new data modality introduces new complexities for analysis, and there is currently no unified toolkit for processing, analyzing, and visualizing spAIRR data in conjunction with spatial transcriptomic data or AIRR data from other modalities. We developed SIRUP to span this gap and provide exactly such an integrated framework for spAIRR data (Engblom et al. 2023; Liu et al. 2022; Zhao et al. 2025). SIRUP enables systematic comparisons of B and T cell clonal diversity, expansion, and evolution across spatially defined regions. Previously, investigating B cell evolution within individual GCs likely required physical microdissection (Sims et al. 2001; Cohen et al. 2002; Lehmann et al. 2025; Kawabe et al. 2026). Using spAIRR data, SIRUP enables analogous *in silico* microdissection using a polygon selection tool within a tissue section (or by importing polygons annotated in QuPath (Bankhead et al. 2017)), allowing researchers to characterize BCR and TCR repertoire composition, clonal relationships, and transcriptomes within and across distinct regions such as GCs.

SIRUP addresses several challenges of spAIRR data, including preprocessing and error correction of long-read AIRR sequence data, recovery of multiple distinct receptor sequences from individual spatial barcodes, AIRR analysis while preserving spatial barcodes, and spatial visualization. SIRUP supports multiple sequencing platforms and modalities, enabling the combination and comparison of B and T cell clones across tissues, compartments, and time points using spatial, single cell, and bulk AIRR sequencing. SIRUP is compatible with previously developed software for spAIRR data, including LongAIRR (Schuck et al. 2026) for processing reads and SPaCeD (Liu et al. 2026) for pairing heavy and light chain BCRs. Importantly, SIRUP interfaces with Immcantation tools for AIRR analysis (Vander Heiden et al. 2014; Gupta et al. 2015; Nouri and Kleinstein 2018; Hoehn et al. 2022) while preserving spatial coordinates for each sequence and provides a foundation for future development for spAIRR methods.

As an example of how SIRUP can drive real biological insights, we used it to compare spatial transcriptomes and BCR and TCR repertoires of thymic eGCs in a patient with MG with canonical GCs in a human tonsil. To our knowledge, this dataset constitutes the first spAIRR dataset of a human thymus. We found that while thymic eGCs contained the principal cellular components of conventional GCs and had highly correlated gene expression profiles, they were significantly enriched for type-I interferon stimulated genes, indicating a greater inflammatory context. B cell clones within thymic GCs were polyclonal and showed signatures of SHM and antigen-driven selection (Yaari et al. 2012). However, for both B and T cell clones, thymic eGCs had lower clonal diversity and fewer clones shared between GCs than did tonsil. Together, these results indicate that thymic eGCs retain most features of conventional germinal centers, but differ from conventional GCs due to their interferon rich environment and comparative isolation of clones within individual GCs.

Our results are consistent with an interferon-driven model of thymic eGC formation in MG. It has been shown that, in thymic epithelial cells, IFN-*β* induces overexpression of the *α* subunit of AChR, the chemokine CXCL13, and the B cell survival factor BAFF (Cufi et al. 2014). Further work has shown that the MG thymus has features of an acquired interferonopathy (Payet et al. 2022). Additionally, type-I IFN signaling in B cells has been shown to promote autoreactive B cell development through both GC and extrafollicular pathways (Domeier et al. 2018). Within the thymic medulla, consistent local access to AChR could support the expansion of AChR binding clones in eGCs. In these data, eGC B cell clones had levels of SHM and signatures of selection comparable to tonsil GC clones, consistent with local affinity maturation within eGCs. Further, eGC T cells showed markers of a T follicular helper cell program (*CXCR5*, *PDCD1*, *ICOS*, *CXCL13* ), another key component of GC reactions. Moreover, B cells within thymic eGC sequences were mostly IgG1, and blood-connected clones were enriched for IgG3, the two predominant subclasses of pathogenic anti-AChR autoantibodies (Rødgaard et al. 1987). Finally, only a minority of eGCs produced B cell clones detected in the blood. Using time-resolved lineage trees, we show that some eGC B cell clones that exported B cells to the blood appeared begin evolving shortly before the estimated onset of MG in this patient, but that most formed after that date, indicating that thymic eGCs may continuously form and release B cells into the blood.

There are several limitations that should be noted for this study. Most importantly, while spAIRR data from multiple sections from tonsil and thymus were analyzed, only one donor was profiled from each category. Further, these patients were not matched for age, sex, or other demographic factors. All data are based on the 10X Visium platform, for which each spatial spot captures multiple cells, so receptors cannot be definitively assigned to individual cells. As a result, we focused only on BCR heavy chains and TCR beta chains. Moreover, different long-read technologies were used to profile each tissue: ONT for the MG thymus, and PacBio for the tonsil (Engblom et al. 2023). It is possible that some of the differences observed among these tissues stem from this difference in sequencing modality. The raw tonsil long-read sequences were not publicly available, and the available long-reads were initially demultiplexed and processed with MiXCR rather than RAD (Vaidya et al. 2026) and SIRUP. We extracted raw sequences from the publicly available data and built a .FASTA file to process with SIRUP in an effort to harmonize processing as much as possible. Each GC from each tissue section was annotated as a separate GC. This may inflate sample sizes if the same GC was captured in multiple sections of the same tissue. Future studies will be needed to validate these findings on a broader cohort profiled with consistent sequencing and demultiplexing technologies.

SIRUP is a dedicated framework for processing and analyzing integrated, multi-modality spatial AIRR-seq and transcriptomic data. Our analysis of eGCs within the MG thymus and their comparison to GC in tonsils illustrates how spatially resolved repertoires can reveal the organization, distribution, and evolution of B and T cell clones within a complex inflammatory environment. As spAIRR technologies mature and become more widely adopted, SIRUP will provide a foundation for investigations of how adaptive immune clones expand, evolve, and interact within and across tissues.

## 4 Methods

### 4.1 Data sources and preparation

#### 4.1.1 Tonsil

Spatial AIRR-seq and spatial gene expression from human tonsil were obtained from (Engblom et al. 2022) (data accessed at https://doi.org/10.5281/zenodo.7961605). Briefly, six tonsil sections (sections 12, 16, 17, 21, 31, and 32) were profiled with 10X Genomics Visium spatial gene expression together with targeted long-read PacBio sequencing of immune receptor transcripts. To increase power in spatial gene expression analysis, we included two additional publicly available tonsil sections without paired immune receptor sequencing (Massoni-Badosa et al. 2024) (data accessed at https://doi.org/10.5281/zenodo.8373756). Single-cell RNA-seq references for deconvolution and validation were obtained from the same tonsil atlas study (Massoni-Badosa et al. 2024).

#### 4.1.2 MG thymus samples and sequencing

Spatial AIRR-seq and spatial gene expression data from were generated from two sections of a thymus sample obtained from a patient with AChR MG enrolled as part of the MGTX trial (Wolfe et al. 2016). At the time of thymectomy, this patient (THY2) was 19 years old, female, had MG for approximately 0.4 years, and was receiving 10mg/day prednisone. Thymus samples were frozen in OCT and originally processed in Jiang et al. (2020), which generated bulk BCR sequences from the same thymus sample and peripheral blood samples taken at the time of thymectomy and 12 months later. Bulk BCR sequence processing was performed as described in Jiang et al. (2020).

Two 10 um sections were cut from fresh frozen thymus tissue samples following 10X Genomics protocol CG000804 (Visium 3’ Fresh Frozen Tissue Preparation Handbook). Gene expression libraries were prepared according to 10x Genomics protocol CG000805 (Visium 3’ Spatial Gene Expression). Libraries were sequenced on the Illumina NextSeq 2000 with a target sequencing depth of 550 million reads per capture area, adjusted for tissue coverage. Raw FASTQ files were preprocessed using Space Ranger v4.0.1 (10x Genomics). Full-length transcript enrichment was performed using RAGE-seq (Singh et al. 2019) on 10*µ*l of cDNA remaining after generation of the Visium 3’ gene expression libraries. Residual cDNA was first amplified using partial read 1 and and TSO primers to generate more material and cleaned with a 1.2x bead cleanup. Target enrichment was then performed per-sample using the Twist Target Enrichment Fast Hybridization Protocol with 500 ng input and 4 *µ*L custom RAGE-seq probes. Enriched libraries were further amplified with Partial Read 1 and TSO primers and uniquely barcoded using Nanopore Native Barcoding primers, pooled, and sequenced on a PromethION flow cell using the Nanopore Ligation Sequencing Kit (LSK114). To increase power in spatial gene expression analysis, we included two additional publicly available MG thymus sections without paired immune receptor sequencing (Yasumizu et al. 2024) (data accessed at https://doi.org/10.6084/m9.figshare.25052546).

### 4.2 Processing spatial immune receptor sequences

For the MG thymus, long-read immune receptor sequences were demultiplexed with RRAD (Vaidya et al. 2026). We used RRAD to assign reads to spatial barcodes, correct barcodes with errors, remove adapter sequences, and output a single file where the finalized barcodes and UMIs were included within each read header. For the tonsil, long-reads had been previously demultiplexed and processed with MiXCR as described in Engblom et al. (2023). We extracted raw sequences from the files Tonsil_all_alignment_customized_hit_des.tsv and Tonsil-descrsR1-ST-Barcode.tsv.gz, both of which are available at https://zenodo.org/records/7326539 (Engblom et al. 2022). Barcode and UMI sequences were extracted via read ID from the columns descrsR1, st_barcode and st_umi in the R1-ST file were linked to the putative receptor sequence derived from the all_alignment file’s targetSequences column. These data were collapsed into a single .FASTA containing the read ID, barcode, and UMI in the header, with the unaligned unannotated sequences as entries. These data were subsequently processed in the same manner as the MG thymus reads.

We first processed each sample into an AIRR-formatted table (Vander Heiden et al. 2018) with SIRUP’s processSpatialSample function, which begins by annotating reads with IgBLAST v1.22.0 (Ye et al. 2013) against the IMGT human germline GENE-DB database (Giudicelli et al. 2005) using airrblast https://github.com/hoehnlab/airrblast, then filters extremely low quality reads, i.e., by keeping only reads with V segment alignment *≥* 100 nt, junction region present and annotated. The function then builds consensus sequences for spatial IDs in two stages. In the first stage, it groups reads by spatial ID and UMI together, and clusters the reads of each group at an identity of 0.95 using vsearch v2.15.2 with pRESTO v0.7.2 (Vander Heiden et al. 2014; Rognes et al. 2016). Reads from the same molecule should only differ by sequencing error, so a loose identity keeps them in the same cluster. For each cluster the function records the number of reads and the number of productive reads. It discards a cluster when no read is productive. It then aligns and builds a consensus sequence with consensus variant frequency 0.51 using only the productive reads of each cluster. If aligned sequences disagree at a particular nucleotide, the most common nucleotide at that location across all aligned sequences is assigned, provided it occurs in at least 51% of aligned sequences. Otherwise, an *N* is assigned. This results in one productive consensus sequence per UMI-spatial ID combination. In the second stage, processSpatialSample clusters the UMI-spatial ID consensus sequences within each spatial ID, at an identity of 1.0 for IGH and 0.99 for TRB, aligns each cluster, and builds one consensus sequence per cluster with consensus frequency 0.51 (as previously). Only consensus sequences supported by at least two reads are kept. Lastly, processSpatialSample re-annotates the consensus sequences with IgBLAST and writes the final AIRR table with airrblast. Consensus sequences were then filtered further to require productive rearrangements with at least 250 unambiguous nucleotides in the sequence alignment and non-missing V gene annotation, J gene annotation, and junction. C gene annotation is made with the initial call to IgBLAST, because the consensus sequence covers the V(D)J region only and carries no constant region to align. When sequences are aligned and clustered, the most common C gene annotation across all aligned sequences is kept, so that each consensus sequence per spatial ID keeps the C gene call of the majority of its constituent reads through both consensus stages. When running IgBLAST, we used the patched .aux files available at https://ftp.ncbi.nih.gov/blast/executables/igblast/release/patch/.

We optimized the default cluster identity and consensus base frequency parameters in processSpatialSample to produce the highest number of high-quality AIRR-sequences in our datasets (Fig. S11). For both IGH and TRB sequences, we varied the within-barcode clustering identity, i.e., how similar sequences must be to be clustered together and assumed to derive from the same cell, selecting from *{*0.8, 0.85, 0.9, 0.925, 0.95, 0.975, 0.99, 1.0*}*. We also varied the base frequency, which determines what fraction of nucleotides in a particular position in a cluster must be the same to avoid an “N” in that position, selecting from *{*0.51, 0.6, 0.7, 0.8, 0.9*}*. We evaluated parameter combinations by the number of high quality consensus sequences recovered, defined as productive sequences supported by at least two reads, with V alignment *≥* 250 nt, J alignment *≥* 30 nt, junction *≥* 10 nt, *≥* 99% unambiguous nucleotides, and no long (*≤* 15 for IGH, *≤* 24 for TRB) internal alignment gaps. For 10X Visium, each 55 *µ*m spot contains many cells, so reads that differ by even one base may come from distinct but clonally related B cells. For B cells, particularly those in the germinal center, SHM could easily produce such a result, so we set the clustering identity at 1.0 for B cells so that non-identical reads are not merged. For T cells, a one nucleotide difference in two sequences at the same spot is more likely to reflect sequencing error, so we set the clustering identity to 0.99. A base frequency of 0.51 produced the most quality sequences.

### 4.3 Spatial gene expression processing and analysis

Visium data from all twelve sections across both tissues were processed identically using Seurat v5.5.1 (Hao et al. 2023) and SeuratObject v5.4.0. Count matrices and hi-res tissue images were loaded with Load10X_Spatial, and spots outside the tissue boundary were removed. Counts were log-normalized (NormalizeData), scaled, and reduced with 2,000 variable features and 30 principal components, followed by graph-based clustering and UMAP. For visualization only, expression was imputed with ALRA (RunALRA) (Linderman et al. 2022). All statistical analyses used raw or log-normalized counts. To increase visibility for the two MG thymus sections profiled in this study, we brightened the H&E images with the Mac Preview app (Tools *→* Adjust color *→* Auto levels).

We annotated GC regions in each section with SIRUP’s interactive selectSpatialPolygons function, tracing polygon boundaries over hi-res H&E images with ALRA-imputed *AICDA* expression displayed as a guide. Spots were assigned to polygons with assignSpatialPolygons. In total, we annotated 24 thymic ectopic GCs across the four thymus sections and 165 GCs across the eight tonsil sections.

Cell-type deconvolution was performed with cell2location v0.1.5 (Kleshchevnikov et al. 2022). As in (Yasumizu et al. 2024), we built a single-cell reference that combined MG thymus (Yasumizu et al. 2024) and tonsil (Massoni-Badosa et al. 2024) atlases, with labels harmonized to 15 shared cell types. We removed genes too sparsely expressed to inform the reference, requiring that they be detected in at least 5 cells. We estimated reference cell-type expression signatures while correcting for differences between reference donors as a batch effect and trained a negative-binomial regression model to give the cell-type signature matrix. Using these signatures, we estimated cell-type abundances across all twelve sections jointly, again treating each sample as a batch. We summarized each spot by the posterior mean abundance of every cell type and normalized abundances to proportions.

To compare tonsil GC vs. thymic eGC cellular composition, we computed one composition vector per section by averaging cell2location proportions over all GC-annotated spots. To test the difference in tissues, we compared center-log-ratio transformed proportions using a PERMANOVA with adonis2 with dist *∼* tissue and 9999 permutations from vegan v2.7.5 (Oksanen et al. 2026). Prior to CLR transformation, zeros were replaced with half of the minimum observed value for all sections.

For pseudobulk analysis comparing thymic eGCs to tonsil GCs, we built one pseudobulk profile per annotated GC by summing raw counts over the spots in each annotated GC polygon. Genes with at least 10 total counts across all pseudobulked GCs and CPM (counts-per-million) *≥* 1 in at least two pseudobulked GCs were retained. Libraries were normalized with edgeR v4.8.2 (Robinson et al. 2010). Differential expression between thymic eGCs and tonsil GCs was tested with limma-voom (limma v3.66.0), including a section-specific random effect. Moderated statistics were computed with eBayes. Genes with Benjamini-Hochberg adjusted *p <* 0.05 and *|* log_2_ FC*| ≥* 1 were called significant. In the Fig. 2f volcano, we highlighted the MSigDB hallmark type-I interferon (*α*) response gene set (Liberzon et al. 2015). Gene set enrichment was performed on the ranked differentially expressed genes with fgsea v1.36.2 (Korotkevich et al. 2019) with a min size 15 and max size 500 using Reactome pathways (Ragueneau et al. 2026). Fig. 2g shows a manually curated, non-redundant subset of pathways that focuses on inflammatory cytokine signaling and cell cycling and division. Full results showing all significant pathways can be found in Supplementary Table 1.

We also compared gene-expression similarity between GC and non-GC compartments across tissues. We annotated GCs in tonsil and eGCs, medulla, and cortex in thymus with SIRUP’s selectSpatialPolygons, summed raw counts within each compartment, and pooled by tissue and compartment into five pseudobulk profiles. For comparability, we normalized libraries to counts per million and applied a log_2_(*x* + 1) transformation, then restricted to genes that were found to be highly variable in at least half of the sections for that sample, which were identified with FindVariableFeatures. We display pairwise Pearson correlations among the five profiles in Fig. 2d. We computed global Moran’s *I* for *MS4A1*, *AICDA*, *CD3E*, *CD4*, and *PDCD1* in each section with SIRUP’s spatialMoran function. All comparisons of Moran’s I over tissue were computed per gene with the Wilcoxon rank-sum test, and *P* -values were FDR-adjusted.

We scored the type-I interferon response per spot with UCell v2.14.0 (Andreatta and Carmona 2021) over the full MSigDB hallmark type-I interferon response gene set (Liberzon et al. 2015), then averaged the per-spot scores within each annotated GC. Scores were compared across all thymic eGCs and tonsil GCs with the Wilcoxon rank-sum test, and each GC polygon was filled by its mean score on the H&E image with SIRUP’s plotSpatialPolygons (Fig. S4). To validate this signal in single-cell data, we scored the same type-I IFN gene set in B cells (GC B, naive/activated B, memory B, and plasma cells) from MG thymus and tonsil (Yasumizu et al. 2024; Massoni-Badosa et al. 2024) with Seurat’s AddModuleScore and compared module scores between tissues with the Wilcoxon rank-sum test.

### 4.4 Spatial TCR analysis of MG thymus and human tonsil

We analyzed TCR beta chains from the two MG thymus sections and the six tonsil sections with paired spatial AIRR-seq and spatial GEX (Engblom et al. 2023). We excluded sequences with CDR3s longer than 30 amino acids, which formed a small, discontinuous cluster (roughly 45 to 70 amino acids) well outside the expected TRB CDR3 length distribution. Because TCRs do not undergo SHM, we defined clones as sequences with identical junction nucleotide sequences using identicalClones from Scoper v1.5.0 (Nouri and Kleinstein 2018). Since all sections from a tissue derive from the same donor, we called clones across sections within each tissue (n = 2 thymus sections and n = 6 tonsil sections).

In addition to the GC polygons described in Section 4.3, we annotated thymic cortex and medulla with SIRUP’s selectSpatialPolygons based on H&E staining, assigning every spot to GC, medulla, cortex or other, with GC taking precedence in the event of any overlap, as eGCs occur within the medulla. To validate polygon tissue annotation, we used gene signature scores for medulla (incorporating *AIRE*, *KRT5*, *KRT14*, *CCL21*, *KRT15* ) and cortex (incorporating *PSMB11*, *PRSS16*, *CD1A*, *CD18*, and *CD1E* ). Tonsil spots outside GCs were labelled non-GC. We quantified TRBV usage per region per section using one sequence per clone. We estimated Hill diversity curves (q = 0 to 4) and clonal rank abundance per region with alphaDiversity and estimateAbundance from Alakazam v1.4.3 (Gupta et al. 2015). To relate clonal expansion to local transcriptional context, we defined a clone as expanded if it comprised two or more TCRs within the donor and selected all thymic spots containing at least one TCR from an expanded clone. We visualized ALRA-imputed expression (Linderman et al. 2022) of T cell marker genes using the DotPlot function from Seurat v5.4.0 (Hao et al. 2023).

### 4.5 Spatial BCR analysis of MG thymus and human tonsil

We analyzed BCR heavy chains from the two MG thymus sections and the six tonsil sections with paired spatial AIRR-seq and spatial GEX (Engblom et al. 2023). We created SIRUP objects to link the processed AIRR tables to the Seurat spatial objects with SIRUP’s createSIRUP function and attached GC polygons with SIRUP’s addPolygons. We clustered BCRs into clones with hierarchicalClones from Scoper v1.5.0, using single-linkage hierarchical clustering among BCRs with the same V gene, J gene, junction length, and a normalized junction nucleotide Hamming distance threshold of 0.1. We constructed clonal germline sequences with createGermlines from Dowser v2.5.2 (Hoehn et al. 2022), and filtered out potential PCR chimeras were filtered with slideWindowDb from SHazaM v1.4.0 (Gupta et al. 2015), all within the SIRUP object using updateReceptors.

For each annotated GC, we computed the number of distinct BCRs, distinct BCRs per location, and distinct clones with SIRUP’s polygonReceptorSummary. We computed clonal diversity within each annotated GC using SIRUP’s polygonDiversity, which applies alphaDiversity from Alakazam v1.5.0 (Gupta et al. 2015) to each polygon in a SIRUP object. We computed Shannon diversity as the natural log of the Hill number at *q* = 1. We normalized BCR abundance as distinct BCRs per spot in each GC polygon. Clonal dominance is defined as the fraction of sequences in a polygon that belong to the largest clone. We tested clonal diversity and BCR abundance with Wilcoxon signed-rank tests.

We computed SHM levels per sequence with observedMutations from SHazaM. We used BASELINe (Yaari et al. 2012), which quantifies selection pressure by comparing the estimated ratio of replacement mutations to silent mutations to that expected under neutral SHM. The analysis in Fig. 4e included all ”GC clones”, which were defined as clones with at least one sequence inside an annotated GC. For each of these clones, we built a consensus sequence and selection scores, combined estimated scores by tissue, and compared tissues with testBaseline. We quantified V gene usage for all GC clones and compared across tissues using Fisher’s exact test (Fig. 4f), and we quantified isotype distribution among all GC sequences and compared across tissues using Fisher’s exact test (Fig. 4g).

We estimated lineage trees for all clones with at least two total sequences and at least one sequence in an annotated GC with getSpatialTrees, which wraps Dowser’s getTrees, (Hoehn et al. 2022) using maximum likelihood (PML) (Schliep 2011) and the HKY substitution model (Hasegawa et al. 1985). All comparisons between tissues were computed via the Wilcoxon rank-sum test. We visualized trees in spatial context (Fig. 4d) using SIRUP’s plotSpatialCloneTreePairs, clustering tree tips with SIRUP’s clusterTreesTips for visual clarity. For ease in visualization, each clone displayed was downsampled to at most 100 tips with Dowser’s sampleClones, balancing across GC-resident versus non-GC and in-section versus out-of-section sequences.

To relate patristic distance (the sum of the branch lengths separating two nodes) to spatial location, we pruned each tree to include the tips observed in a given section and computed pairwise patristic distances with SIRUP’s tipPatristicMatrix. We classified each pair of tips as ”within GC” if they were located in the same annotated GC and ”between GCs” if they were located in distinct GCs. Patristic distances were compared using a linear mixed effects model with a random intercept for clone (patristic_distance *∼* within_or_between_GC + (1*|*clone_id)) (Fig. 4i). Any pair including a tip located outside of a GC was not considered for this analysis. We tested the spatial autocorrelation of individual clones with join-count statistics using SIRUP’s spatialCloneJoinCount function, which uses spdep’s joincount.test (Bivand and Wong 2018) to build a tissue-wide spot neighbour graph per section. The analysis included each expanded clone with at least one sequence in a GC and found in at least two distinct spatial locations, and we compared the standardized join-count statistic between tissues with a Wilcoxon rank-sum test (Fig. 4h). We computed clonal spatial spread, defined as the mean normalized pairwise physical distance between all observed sequences in a clone for GC clones with SIRUP’s spatialCloneSpread.

### 4.6 Multimodal analysis of B cells in the thymus and peripheral blood of a patient with MG

To track B cell clones across tissues, we constructed one SIRUP object that holds both spatial MG thymus sections together with the matched bulk BCR-seq with createSIRUP. We added previously annotated GC polygons with addPolygons. The combined SIRUP object contained two thymus spatial Seurat objects and associated spatial BCR-seq, along with bulk BCR-seq from the thymus, peripheral blood at the time of thymectomy (month 0), and peripheral blood approximately one year post-thymectomy (month 12). Bulk BCRs were processed as in Jiang et al. (2020), and we applied the same quality filters used for the spatial data on the bulk BCRs, including productive IGH rearrangements with at least 250 unambiguous nucleotides in the sequence alignment and non-missing V gene, J gene, and junction annotations.

We clustered BCRs into clones across all modalities with hierarchicalClones from Scoper v1.5.0 at a threshold of 0.1, then constructed clonal germline sequences with createGermlines from Dowser v2.5.2 (Hoehn et al. 2022), and filtered out potential PCR chimeras were filtered with slideWindowDb from SHazaM v1.3.2 (Gupta et al. 2015), all within the SIRUP object using updateReceptors.

For each clone we recorded its presence in four compartments: spatial thymus, bulk thymus, blood at month 0, and blood at month 12 (Fig. 5b). A clone was denoted as eGC-resident if at least one of its spatial sequences fell inside an annotated GC polygon, and blood-connected if it had at least one sequence in either blood sample. Using the spatial sequences of eGC-resident clones, for which sub-isotype information is available, we compared the sub-isotype (C gene) distribution of blood-connected clones against thymus-exclusive clones with Fisher’s exact test (Fig. 5d).

For validation, we investigated clonal overlap between the spatial thymus BCRs, the bulk thymus BCRs, and bulk thymus BCRs from another patient with MG. The other patient, THY3 in Jiang et al. (2020) was also enrolled in the MGTX trial (Wolfe et al. 2016). The THY3 bulk BCRs were processed and filtered identically to the bulk BCRs for THY2. The three sets of BCRs were clonally clustered with hierarchicalClones from Scoper v1.5.0 at a threshold of 0.1, then we examined the proportion of clones in the spatial thymus found in the bulk datasets (Fig. S9).

We estimated genetic distance phylogenetic trees for all clones with at least two total sequences and at least one sequence in an annotated eGC with SIRUP’s getSpatialTrees (Hoehn et al. 2022) using maximum likelihood (PML) (Schliep 2011) and the HKY substitution model (Hasegawa et al. 1985). We plotted the tree for clone Thy2-4 in the spatial context with SIRUP’s plotSpatialCloneTreePairs, clustering and coloring tree tips into monophyletic clusters with SIRUP’s clusterTreesTips for visual clarity (Fig. 5c).

We compared the transcriptomes of eGCs that contain blood-connected clones to eGCs containing only clones confined to the thymus. We computed pseudobulk profiles for each eGC by summing raw Visium counts over its spots. We tested differential expression with limma-voom (limma v3.66.0) (Law et al. 2014), including the thymus section as a covariate, after edgeR TMM normalization (edgeR v4.8.2) (Robinson et al. 2010) and the same expression filters used for the tonsil vs. thymus eGC pseudobulk analysis described previously. Gene set enrichment was performed on the ranked differentially expressed genes with fgsea v1.36.2 (Korotkevich et al. 2019) with a min size 12 and max size 500 using Reactome pathways (Ragueneau et al. 2026). Fig. 5e shows a manually curated, non-redundant subset of pathways, and full results are given in Supplementary Table 2. We then scored each spot in all eGCs for a GC proliferation program with UCell v2.14.0 (Andreatta and Carmona 2021), using the union of the MSigDB hallmark (Liberzon et al. 2015) E2F_TARGETS and G2M_CHECKPOINT gene sets, and averaged the score over the spots of each eGC. We then assessed the correlation of the proliferation score in each eGC with the number of blood-connected clones in the eGC with Spearman’s rank correlation.

Due to the dramatically different mutation rates of GC B cells and quiescent effector (non-GC) B cells, we used TyCHE v1.0.1 (Fielding et al. 2026) to build time-resolved trees. TyCHE is a package for the Bayesian phylogenetics framework BEAST2 (Bouckaert et al. 2019) that estimates time trees of populations with distinct evolutionary rates by simultaneously inferring ancestral cell types and linking rates of mutation across the tree to those reconstructed cell types.

We built TyCHE trees for all clones with at least 5 sequences, at least one tip in an annotated eGC from the spatial BCR data and at least one tip in the bulk blood BCR data sampled from either time point. This yielded 18 clones in total. Clones were downsampled using Dowser’s sampleClones to at most 100 tips, balancing over cell type, data source, and polygon if necessary. Tips were dated by sampling time in days relative to thymectomy: thymus and month 0 blood samples at day 0, and month 12 blood samples at day 365. To apply the same specifications to all our clones at once, we used a template-based pipeline for running TyCHE from within Dowser v2.5.1.999 (GitHub commit 7406935), using TyCHE v1.0.1, BEAST v2.7.7, and BEAST_CLASSIC v1.6.3. We used TyCHE’s standard Expected Occupancy model with two types and fixed type-linked rates of mutation, “GC” = 4.9 *×* 10*^−^*^3^ mutations/nt/week (Fielding et al. 2026) and “other” set arbitrarily low at 7 *×* 10*^−^*^6^ mutations/nt/week. Spatial BCRs were labeled as “GC” if they were inside a polygon or “other” if they were outside of a polygon. Bulk BCRs were labeled as “other” if they were from the blood. Bulk BCRs from the thymus were treated as ambiguous and their cell types were estimated like those of internal nodes by the model. We constrained our model to allow switches from “GC” to “other” and to disallow switches from “other” to “GC”, and set the type-switch rate prior as a gamma distribution with *α* = 0.001 and *β* = 5. We used the HKY nucleotide substitution model (Hasegawa et al. 1985) with equilibrium nucleotide frequencies fixed to the empirical frequencies, computed for each clone from its sequences, and a lognormal prior on the transition/transversion rate ratio *κ* with recommended values for BCR analysis (*µ* = 0.67, *σ* = 0.2, i.e., with mean *≈* 2). We used a Bayesian skyline coalescent tree prior with 5 intervals. To include germline sequences, we rooted each tree at its germline following TyCHE’s standard germline-rooting approach (Fielding et al. 2026). The getTimeTreesIterate function in Dowser was used to sample the posterior distribution using MCMC with a chain length of 10^8^ steps with a target of 2000 samples and 200 labeled tree samples. If convergence was not reached, the MCMC chain was resumed for an additional 10^8^ steps up to 20 total times. Convergence was evaluated with the criteria of all parameters operated on, except internal node states, reaching an effective sample size of greater than 200. This model converged for all clones. The first 10% of the samples of each chain were discarded as burn-in. We estimated differentiation times across all sampled posterior trees after burn-in using the getDiffPoints function in Dowser, which calculates the differentiation time as the height of each sampled non-GC B cell’s most recent ancestral GC node, reduced by the expected amount of time in the GC state on the intervening branch (Fielding et al. 2026). We summarized the mean and 95% highest posterior density (HPD) interval of these differentiation times, where the 95% HPD interval is the narrowest interval that contains 95% of the posterior samples.

### 4.7 Use of AI tools

Claude Sonnet 5.5, Codex GPT 5.6 Terra, 6.1 Sol, and 6.0 Astra were used to refactor, debug, harden, and document R code for the SIRUP package, RRAD package, and analyses. Claude Sonnet 5.5 was used to write and edit code to build figure panels with proper spacing. Claude Sonnet 5.5 and Codex GPT 6.1 Sol were used to check the manuscript for typographical, mathematical, and citation errors, as well as to help create .bib citations for references. Codex GPT 6.1 Sol was also used to help polish early versions of the manuscript.

## 5 Software availability

SIRUP is available as an R package on GitHub: https://github.com/hoehnlab/SIRUP. Vignettes showing how to use SIRUP are available at https://spairr-sirup.readthedocs.io/. Scripts to reproduce these analyses are available at https://github.com/hoehnlab/publication_scripts/tree/main/Melton_2026.

## 6 Data access

All raw and processed sequencing data generated in this study have been submitted to the NCBI Gene Expression Omnibus (GEO; https://www.ncbi.nlm.nih.gov/geo/) and will be released upon publication.

## 8 Acknowledgments

Development of SIRUP was supported by National Institutes of Health grants R35GM160119 (~$50,200 total costs) and T32CA134286 (~$6,700 total costs), and was approx. 90% funded through US federal funding. Spatial sequencing work done by the Single Cell Genomics Core at Dartmouth was subsidized by COBRE (P20GM130454). This shared resource was supported in part by NCI Cancer Center Support Grant P30CA023108, NIH grants S10OD030242, and S10OD025235. The MGTX trial, which was the source of the MG thymus tissue, was funded by NINDS Grant U01NS042685. We would like to thank Dr. Henry J. Kaminski for supplying frozen MG thymus tissue. The content is solely the responsibility of the authors and does not necessarily represent the official views of the National Institutes of Health. This work was supported in part by computational resources provided through Anthropic’s AI for Science Program.

Author contributions: H.J.M. and K.B.H. conceived the idea for SIRUP. E.S. and F.W.K. performed sequencing experiments. H.J.M, C.M.V, and A.P. developed the software. H.J.M, A.P., and J.J.F. analyzed the data. H.J.M, A.P., C.M.V., J.J.F, E.S., K.C.O., and K.B.H. wrote the manuscript.

