## Supplemental Figures for "SIRUP, a toolkit for spatial B and T cell receptor repertoires, reveals differences between normal and ectopic germinal centers in myasthenia gravis"

### SIRUP: A unified toolkit for processing and analyzing spatial AIRR-sequencing data – Supplement

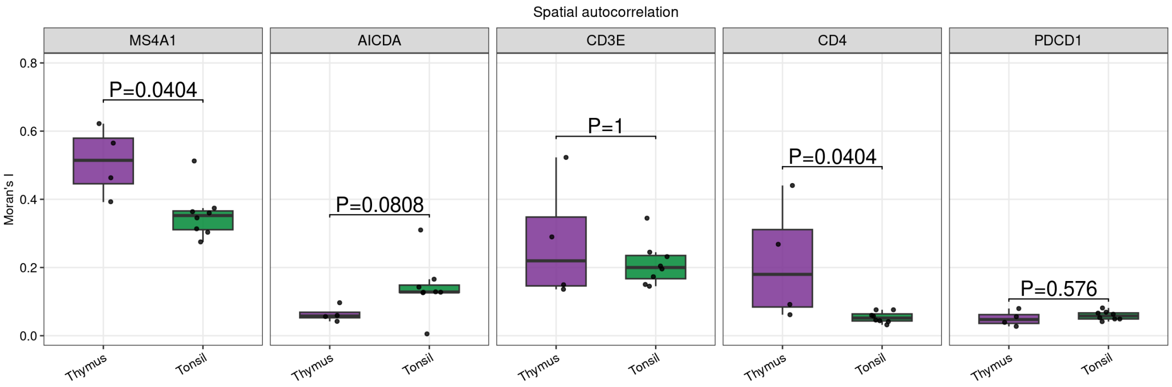


Supplemental Figure S1: Spatial autocorrelation of marker genes *MS4A1* (B cells), *AICDA* (germinal center B cells), *CD3E* (T cells), *CD4* (T helper cells), and *PDCD1* (Tfh). Measured using Moran's I across all tonsil and MG thymus sections. Comparisons are made using the Wilcoxon rank-sum test, and p-values are FDR-adjusted.

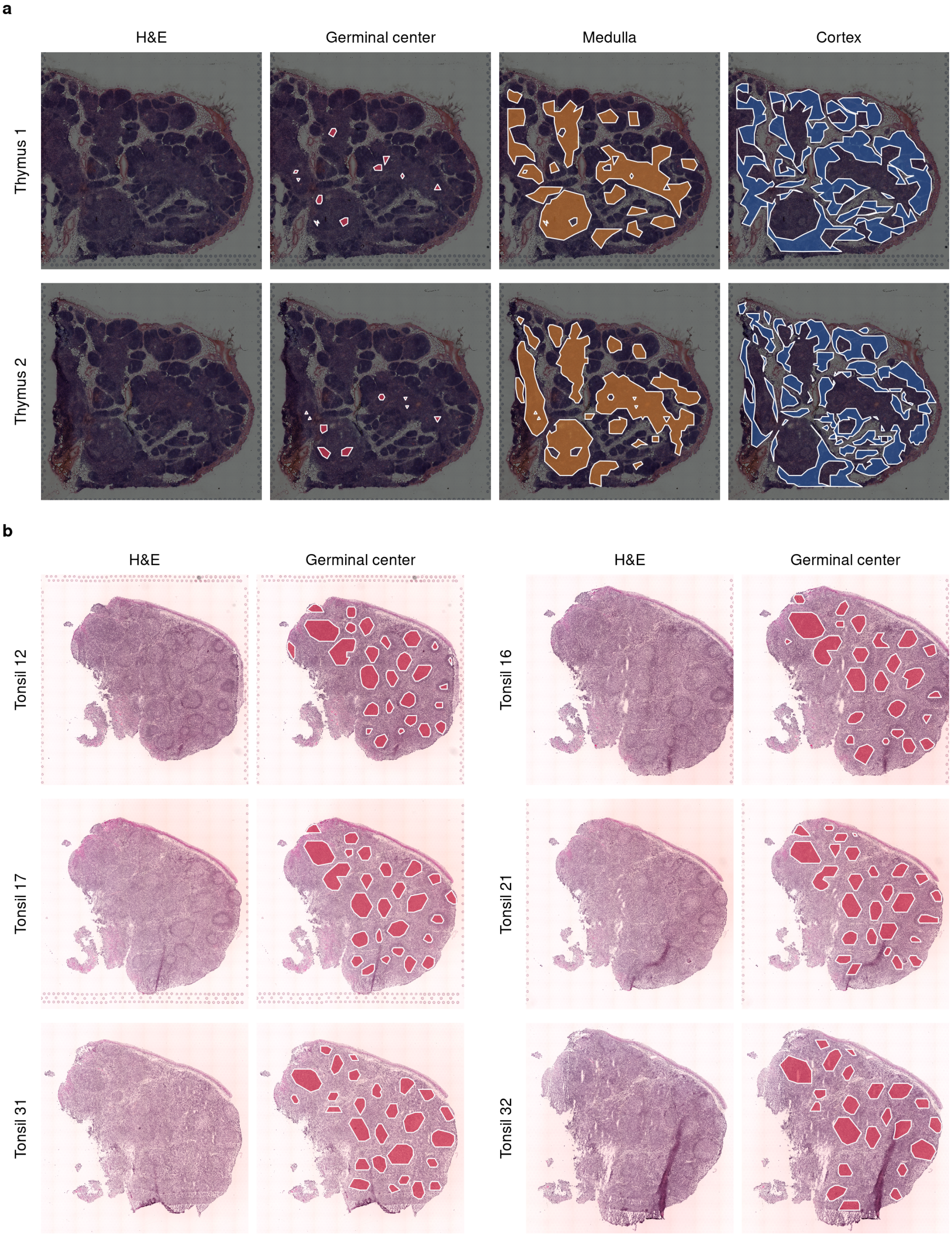


Supplemental Figure S2: Annotated polygons for all germinal centers in all sections of MG thymus and tonsil, as well as medulla and cortex in MG thymus.

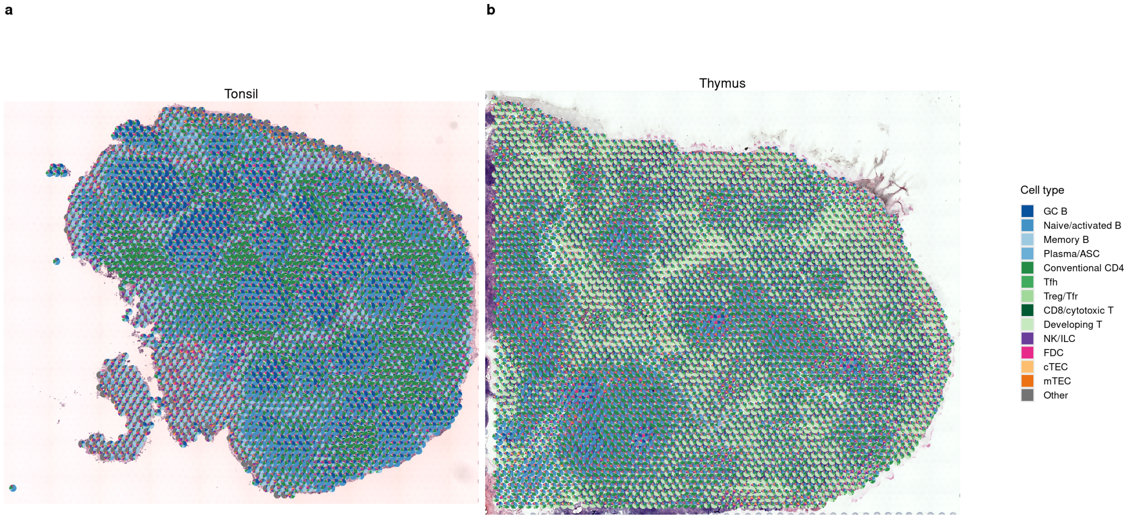


Supplemental Figure S3: Estimated cell-type proportions per spot calculated using cell2location. Pie charts represent the estimated cell-type proportions at each spot. Myeloid cells and stromal cells are collapsed into the other category. One representative section from each of tonsil (Tonsil 12) and thymus (Thymus 1) is shown.

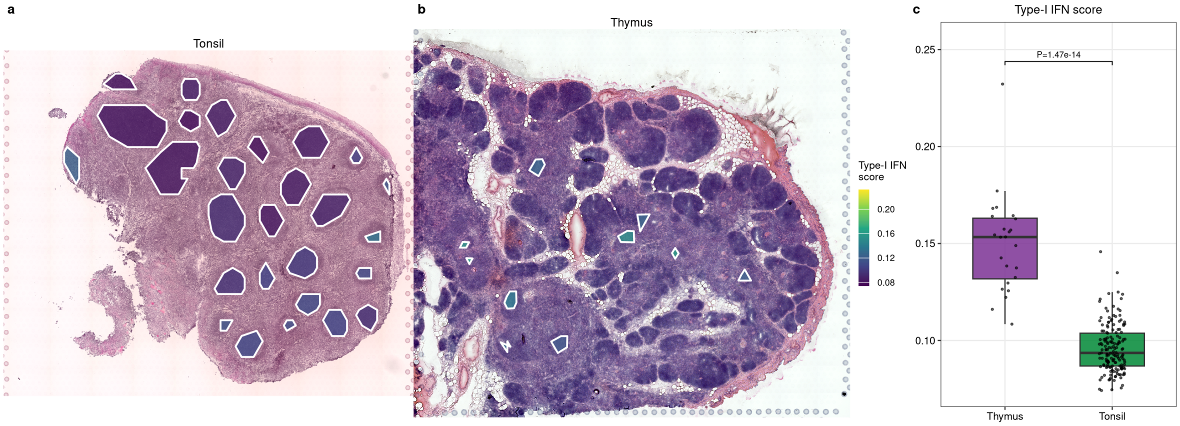


Supplemental Figure S4: Type-I IFN score calculated using UCell over the MSigDB hallmark IFN-$\alpha$ response gene set, then averaged across all spots within each annotated GC. One representative section from each of tonsil (Tonsil 12) and thymus (Thymus 1) is shown. **(a)** Type-I IFN score displayed in polygons in a representative tonsil slice. **(b)** Type-I IFN score displayed in polygons in a representative thymus slice. **(c)** Type-I IFN scores for all annotated GCs in thymus and tonsil, compared with the Wilcoxon rank-sum test.

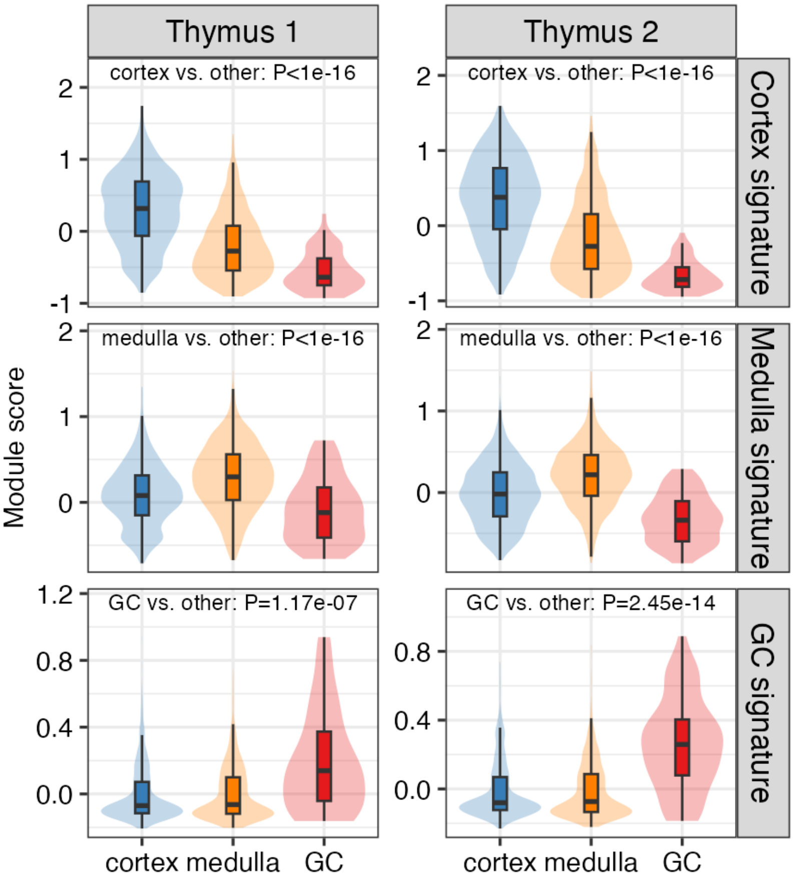


Supplemental Figure S5: Cortex, medulla, and GC module scores across annotated polygons in both thymus samples. Comparisons were made with the Wilcoxon rank-sum test, comparing the tissue denoted in the score with the other two tissues pooled together.

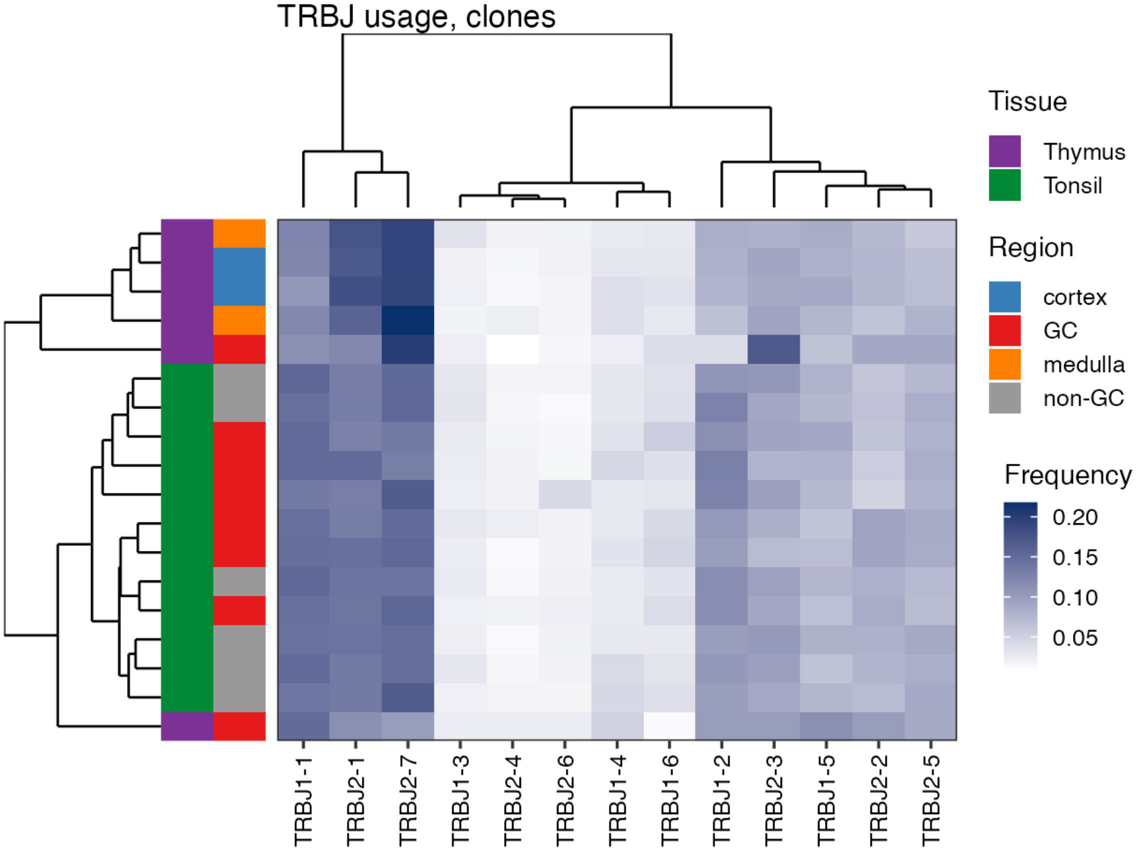


Supplemental Figure S6: *TRBJ* usage across clones, broken down into thymus eGC, medulla, and cortex, and tonsil GC and non-GC. Rows and columns were ordered by hierarchical clustering.

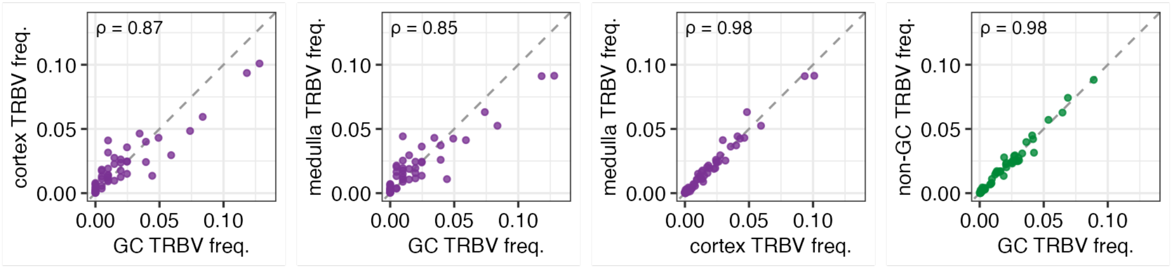


Supplemental Figure S7: Spearman correlation of *TRBV* usage rates between tissue regions.

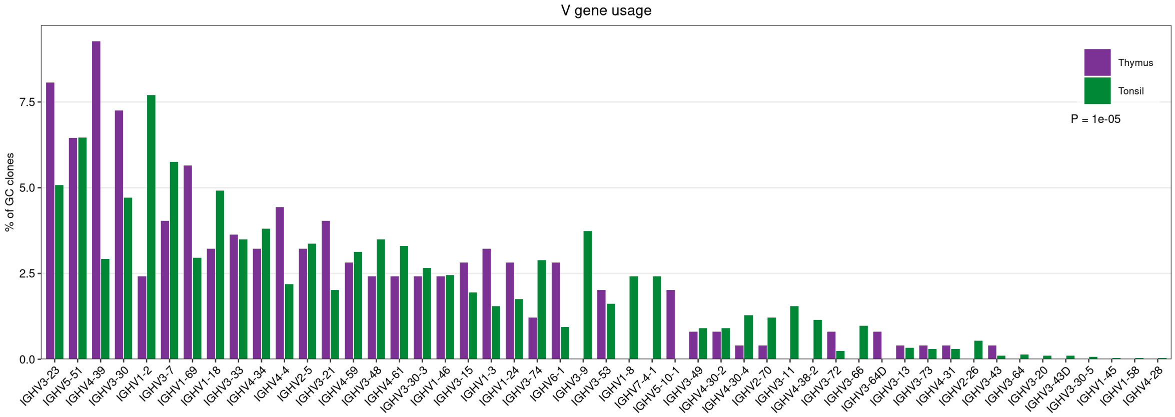


Supplemental Figure S8: Heavy chain V-gene usage in GC clones in thymus and and tonsil. The difference in usage was tested using Fisher's exact test.

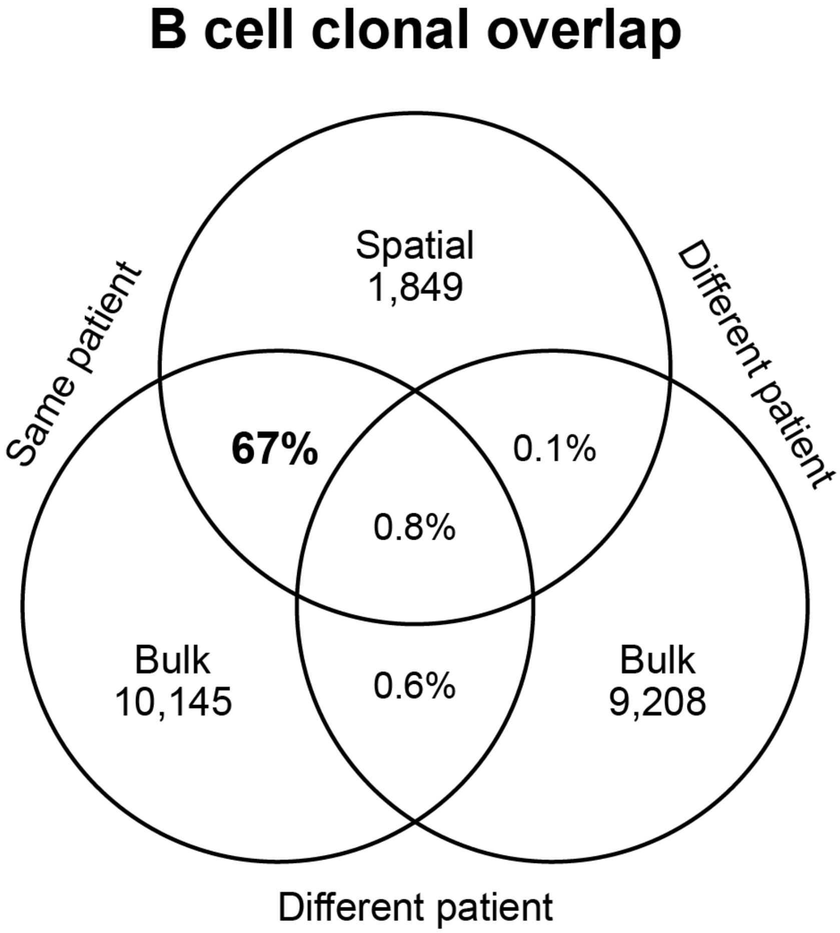


Supplemental Figure S9: Clonal overlap among spatial and bulk BCRs from the patient with MG discussed throughout the study (THY2) along with bulk BCRs from another patient with MG (THY3). Numbers in the individual regions of the Venn diagram represent the total number of expanded clones in each sample, and the percentages in overlapping regions represent the percent of spatial clones that are also found in other samples.

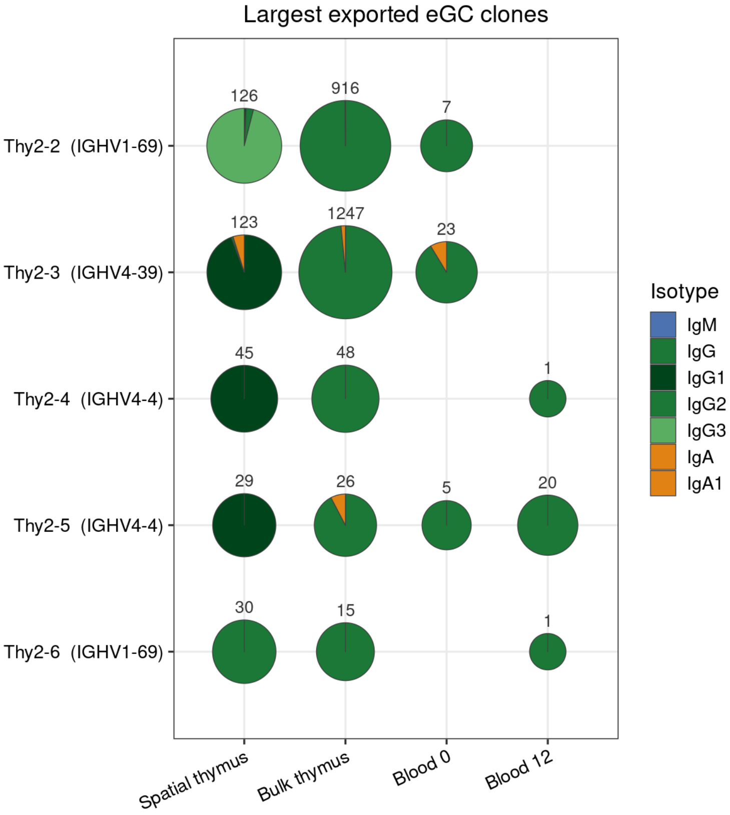


Supplemental Figure S10: Graphical description of six largest thymic eGC clones exported to peripheral blood. IGH-V genes are given for each clone. Pie charts represent sequences in a clone in distinct compartments, with slices colored by isotype. Size of pie chart represents the number of sequences in a given compartment. Bulk BCR sequences do not have sub-isotype information, so this is included only for spatial BCR sequences.

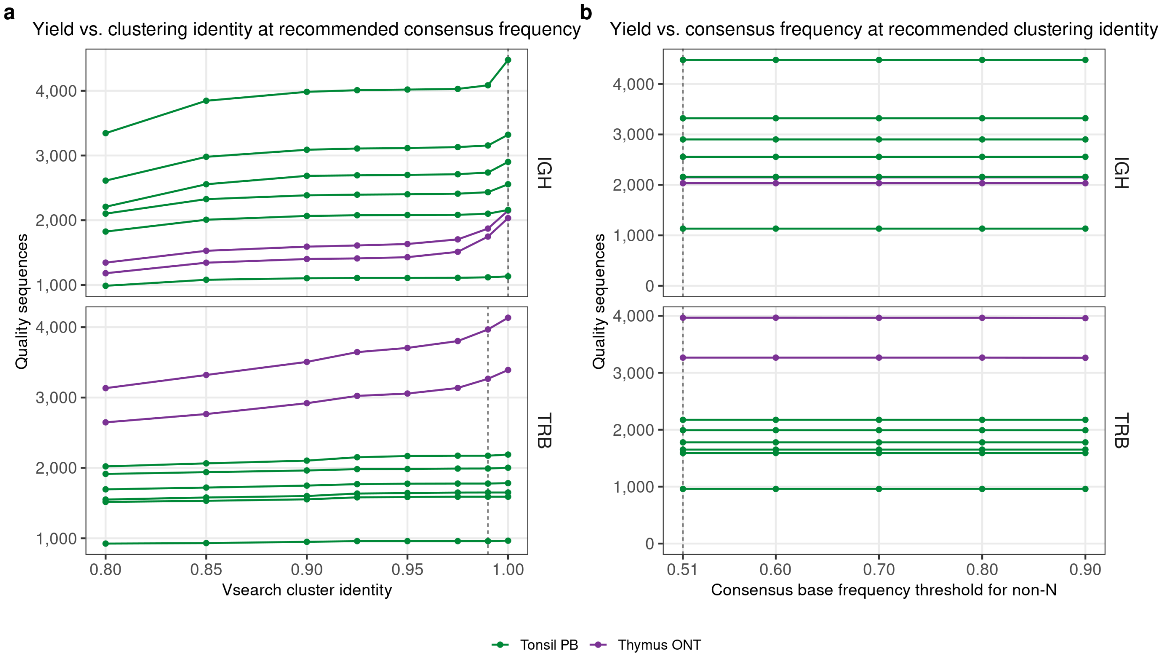


Supplemental Figure S11: Exploration of parameters used in processing demultiplexed spAIRR data with SIRUP. Each line represents one tissue section, purple is MG thymus with long-reads sequenced on Oxford Nanopore and green is tonsil with long-reads sequenced on PacBio. The number of quality sequences derived from IGH (top) and TRB (bottom) are displayed. A quality sequence is defined as a productive rearrangement of with support from at least two molecular reads, V segment alignment $\geq 250$ nt, J segment alignment $\geq 30$ nt, junction length $\geq 10$ nt, at least 99% unambiguous nucleotides, and no internal alignment gap longer than 15 nt for IGH or 24 nt for TRB. **(a)** Quality sequences recovered against the vsearch clustering identity of the barcode stage, at a consensus base frequency of 0.51. The dashed line marks the identity used, 1.0 for IGH and 0.99 for TRB. Yield increases with increased cluster identity. **(b)** Quality sequences recovered against the consensus base frequency threshold, at the identity used in each chain. The dashed line marks the frequency used, 0.51. Yield marginally decreases for decreasing frequency.
